# Genotype-informed spatial profiling reveals immune escape in myelofibrosis

**DOI:** 10.64898/2026.11.30.770045

**Authors:** Jeetayu Biswas, Samuel Taylor, Pu Zhang, Angela Youn, Baher Krayem, Nabih Maslah, Alexander M. Lewis, Beatrice Zhang, Rob Stanley, Yue Huang, Amritha Varshini Hanasoge Somasundara, Catherine Snopkowski, Ning Fan, Eric Rosiek, Kimon Argyropoulos, Ali Cihan, Lizbeth Mendoza Navarrete, Cynthia Castro, Omar Elganzouri, Chris Famulare, Amanda Blouin, Aaron D. Goldberg, Brian Chernak, Sergio Giralt, Charlotte Hughes, Susan DeWolf, Ronan Chaligne, Roni Tamari, Anthony F. Daniyan, Joseph M. Chan, Raajit K. Rampal, Omar Abdel-Wahab

**Affiliations:** Molecular Pharmacology Program, Memorial Sloan Kettering Cancer Center, New York, NY; Leukemia Service, Department of Medicine, Memorial Sloan Kettering Cancer Center, New York, NY; Human Oncology and Pathogenesis Program, Memorial Sloan Kettering Cancer Center, New York, NY; Medical Scientist Training Program, Weill Cornell College of Medicine, New York, NY; Université Paris Cité, APHP, Hôpital Saint-Louis, Laboratoire de Biologie Cellulaire, Paris, France; SAIL: Single-cell Analytics Innovation Lab, Memorial Sloan Kettering Cancer Center, New York, NY; Computational Oncology Program, Memorial Sloan Kettering Cancer Center, New York, NY; Molecular Cytology Core Facility, Memorial Sloan Kettering Cancer Center, New York, NY; Department of Pathology and Laboratory Medicine, Memorial Sloan Kettering Cancer Center, New York, NY, USA; Center for Hematologic Malignancies, Memorial Sloan Kettering Cancer Center, New York, NY; Adult Bone Marrow Transplant Service, Department of Medicine, Memorial Sloan Kettering Cancer Center, New York, NY, USA

## Abstract

Myelofibrosis (MF) is an aggressive myeloproliferative neoplasm (MPN) characterized by activating mutations in the JAK-STAT pathway. MF is only curable by allogeneic hematopoietic stem cell transplantation (alloHCT), yet 10-30% of patients relapse and biologic determinants of relapse are poorly defined. Here through molecularly informed in situ single cell spatial analysis of 70 bone marrow core biopsies (∼4.7×10^6^ cells) from 31 MF patients, we discover mutant clone-immune cell interactions and niches enriched in MF patients relapsing following alloHCT and develop means to overcome immunosuppressive signals enriched in niches at relapse. We detected JAK2-mutant and sex chromosome transcripts in single cells within bone marrow tissue, recapitulating clinically obtained mutation frequencies and donor-host chimerism. JAK2-mutant cells exhibited lineage-specific transcriptional changes with mutant megakaryocytes upregulating the profibrotic cytokine TGFβ1 and immune evasion molecules concordant with suppression of cytotoxic NK and CD8 T cell function near JAK2-mutant clones. This immunosuppressive microenvironment was overcome by introducing a dominant negative TGFBR2 receptor in minor histocompatibility antigen-directed T cells targeting JAK2 mutant cells and mutant CALR-directed CAR-T cells. This study establishes genotype-informed spatial profiling of clinical bone marrow biopsies in MPN patients, reveals a JAK2-dependent, TGFβ1 immune architecture in advanced MF, and nominates strategies to enhance immunotherapies in MF.

## INTRODUCTION

Myeloproliferative neoplasms (MPNs) are clonal hematopoietic stem cell (HSC) disorders driven by activating mutations in JAK2^1–5^, CALR^6,7^, or MPL^8,9^ that converge on activation of JAK/STAT signaling^10^, confer a competitive advantage to mutant stem and progenitor cells^11^ and promote chronic cytokine production.^12,13^ Myelofibrosis (MF) is a subtype of MPN characterized by progressive bone marrow fibrosis mediated by cytokines such as TGFβ and TNFα^14–16^ leading to extramedullary hematopoiesis, splenomegaly, constitutional symptoms, bone marrow failure, progression to acute leukemia, and reduced life expectancy.^17–20^

Allogeneic hematopoietic stem cell transplantation (alloHCT) is the only curative therapy for MF. However, transplant-related mortality remains substantial (17-28% at 1 year)^21–23^ and 10-30% of patients with MF relapse following alloHCT^21^, the biological basis of which remains poorly understood. Graft-versus-host disease (GVHD) is linked to lower relapse rates in patients with MF, implicating donor-derived immune responses in graft-versus-MF (GvMF) activity.^21,22^

Most prior approaches to understanding the bone marrow microenvironment in patients with MPNs have relied on analysis of peripheral blood or disaggregated cells aspirated from the bone marrow. This has led to important new insights on MPN driver mutations within single cells and discoveries about the ontogeny of MPNs in patients.^24–27^ However, these approaches systematically under-represent adherent and matrix-associated cell types such as megakaryocytes, stromal cells, endothelial cells, and osteoclasts, and do not capture spatial relationships between clones and their niches.^28,29^ By contrast, formalin-fixed, paraffin-embedded (FFPE) core biopsies preserve both tissue architecture and clinically relevant histopathology. In fact, high throughput spatial proteomic methods have recently been utilized to elegantly dissect the basis for fibrosis reversal post-allogeneic transplant in patients with MF.^30^ However, recent advances in in situ transcriptomics now permit spatially resolved RNA profiling on FFPE sections to potentially add mutational data within tissue, but existing implementations typically lack mutation-level resolution and cannot directly delineate mutant versus wild-type (WT) cells.^31,32^

To address these limitations, we extended the Xenium in situ platform (10x Genomics) with custom mutation- and sex chromosome-specific probes to detect JAK2 V617F and co-occurring mutations directly in FFPE bone marrow core biopsies. We applied this approach to serial bone marrow biopsies from a cohort of patients with MF undergoing alloHCT, some of whom were in long-term remission following transplant while others relapsed. The characteristic founder mutations in MPNs make them ideal for studies of lineage tracing.^27^ At the same time, the dramatic immune reconstitution and tissue remodeling that accompanies alloHCT in a fibrotic bone marrow makes MF a powerful setting to understand how the disease microenvironment changes as patients progress toward cure or relapse. By overlaying mutant and host/donor cell identification onto high-dimensional spatial transcriptomic data and integrating neighborhood and niche analyses, as well as extending mutant-cell assignments beyond through a new spatial mutation imputation method, we characterized clone identity, lineage state, and microenvironmental context at single-cell resolution (**Fig. 1a**). We hypothesized that local microenvironmental factors, including cell-intrinsic gene expression changes as well as the spatial organization of mutant cells and their relationship to effector or regulatory immune subsets, determine whether allo-immunity results in cure or relapse.

**Fig. 1.**
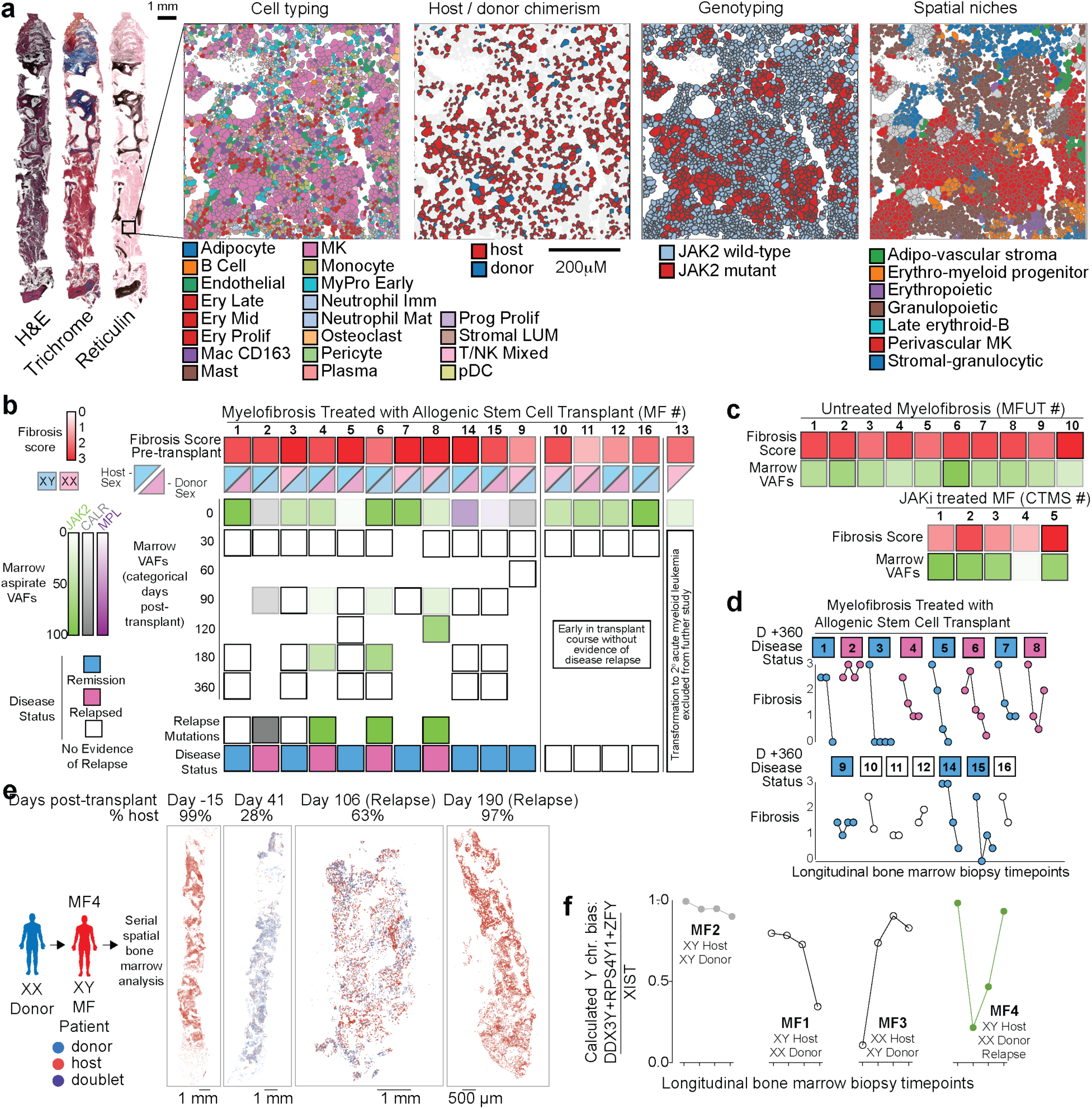
Genotype informed single cell, spatial profiling of myelofibrosis (MF) cohort and host/donor chimerism. **(a)** Overview of bone marrow genotype-informed spatial profiling. Representative images of archival FFPE bone marrow after undergoing xenium profiling with matched section hematoxylin and eosin (H&E) staining and adjacent section trichrome and reticulin staining. Individual panels highlight Xenium based data (left to right) including cell typing, host/donor chimerism (cells are colored by donor / host sex chromosome probes), JAK2 V617F based cell genotyping (cells are colored based on JAK2 wild-type (WT) or JAK2 V617F specific probes) and identification of cellular neighborhoods and niches. Abbreviations: Ery Iron: iron-loading erythroblast; Ery late: late erythroblast; Ery Mid: mid-stage erythroblast; Ery Prolif: proliferating erythroblast; Mac CD163: CD163+ macrophage; MK: megakaryocytes; Mono S100A9: S100A9+ monocyte; Mono VCAN: VCAN+ monocyte; MyPro early: early myeloid progenitor; MyPro SP1: SPI1+ myeloid progenitor. Neutrophil Imm: immature neutrophil, Neutrophil Mat: mature neutrophil; pDC: plasmacytoid dendritic cell; Prog Prolif: proliferating progenitor; Stromal LUM: LUM+ stromal cell. **(b)** Clinical overview of MF patients treated with allogeneic hematopoietic stem cell transplantation (alloHCT). n=16 patients contributing 55 biopsies (identifiers for these patients are referred to as “MF” followed by the indicated patient number). Top rows: pre-transplant fibrosis grade, donor/host sex pairing. Middle rows: driver/co-mutations (JAK2, CALR, MPL, IDH2) with serial variant allele frequencies (VAFs) from bulk clinical mutational analyses. Bottom rows: disease status at day 360, and beyond, post-alloHCT. NED: no evidence of disease. **(c)** Clinical and molecular features of untreated MF (n=10 patients contributing 10 biopsies, identifiers for these patients are referred to as “MFUT” followed by the indicated patient number) and MF treated with JAK inhibitors (n=5 patients contributing 5 biopsies; identifiers for these patients are referred to as “CTMS” followed by the indicated patient number). Panels summarize fibrosis, prior therapies, and driver mutation VAFs. **(d)** Longitudinal fibrosis scores per patient from pre-transplant through post-transplant timepoints. Lines represent individual patients, circles represent bone marrow biopsy timepoints, grey shading highlights relapsing cases, which show persistently high or recurrent fibrosis compared with patients in durable remission. **(e)** Representative whole biopsy images of spatial donor/host chimerism in a representative relapsing patient (MF4). Pre-transplant and post-transplant sections (day 30, 90, and 180) reveal incomplete donor engraftment at day 30 and persistence or expansion of host-derived compartments at relapse at days 90 and 180. **(f)** Spatial, single cell RNA based Y-chromosome bias over time in patient receiving sex-mismatched alloHCT. Line plots show RNA-based Y-chromosome expression bias transitioning from host-dominant to donor-dominant in remission patients and remaining mixed or reverting to host-dominant in relapse.

Here we find that spatial transcriptomics enables specific, quantitative detection of JAK2-mutant cells in situ and can track their clearance or re-emergence after alloHCT. Using these methods we define a lineage-resolved atlas of the MF bone marrow including megakaryocytic, stromal, and vascular compartments. We find that JAK2-mutant megakaryocytes expressed higher levels of *TGFB1* as well as upregulated numerous immune evasion molecules selectively in relapsed patients. These observations motivated us to armor antigen-specific engineered T cells targeting MF antigens with a dominant negative TGFβ receptor II (dnTGFBRII)^33–35^ to overcome the immunosuppressive bone marrow microenvironment. These changes preserved *in vitro* antitumor activity of both T cell receptor (TCR) engineered T cell targeting minor histocompatibility antigens^36^ targeting JAK2 mutant cells as well as chimeric antigen receptor (CAR) T cells targeting mutant CALR.^37–39^ Our findings establish a spatial framework for understanding cure versus relapse in MF after transplant and highlight microenvironmental states that can be targeted with engineered T cell therapies.

## RESULTS

### Clinical cohort and study design

We assembled a cohort consisting of 31 clinically and genetically annotated patients with MF who contributed 70 bone marrow core biopsies. In this cohort, 87% of patients (27/31) had a JAK2 V617F driver mutation while 6.5% of patients had a type I CALR mutation and 6.5% of patients had a MPL mutation (**Supplementary Table 1**). Bone marrow biopsies from the entire 31 patient cohort underwent single cell spatial transcriptomic analyses to characterize cell types (based on gene expression), in situ analyses of MF driver mutations, host donor chimerism, and characterization of interacting niches of cells (**Fig. 1a**). Importantly, 16 of the 31 patients were planned to undergo alloHCT and we were able to capture three or more longitudinal pre- and post-transplant samples in 10 of these 16 patients (**Extended Data Fig. 1a-b**).

We focused on genetic and transcriptional characterization of the JAK2 V617F mutation in situ within cells given that it is the most frequent mutation in MF patients and its particular enrichment in this cohort. Of the 31 total patients, bone marrow biopsies from 10 patients were collected prior to any therapy (all of which were JAK2 V617F mutant) and another 5 patients had bone marrow samples while on treatment with a JAK inhibitor (all of which were also JAK2 V617F mutant) (**Fig. 1b-c**). The remaining 16 patients in the allo-HCT cohort contributed 55 bone marrow core biopsy samples with a median of four post-transplant timepoints spanning a median of 6.3 months (**Extended Data Fig 1b**, and **Supplementary Table 1**). For transplanted patients, we curated clinical data including pre-transplant fibrosis grade (categorized as grade 0–3), donor/host sex match, transplant conditioning, GVHD prophylaxis, baseline MF driver mutation status, variant allele fractions from MSK-IMPACT targeted sequencing^40^, and outcome at 360 days post-transplant (categorized as remission, relapse, or death) (**Fig. 1b, Supplementary Table 1**). Of these 16 patients, seven achieved post-transplant remission at day +360, four had no evidence of relapse at day +30, four had disease relapse, and one transformed to AML prior to transplant (**Fig. 1b-c**, **Extended Data Fig. 1a-b, Supplementary Table 1**). The 55 biopsies from patients with MF undergoing alloHCT consisted of 21 biopsies at the pre-transplant period, 23 at the time of remission post-transplant, and 11 at relapse post-transplant (**Extended Data Fig. 1b**). Consistent with clinical responses from transplant, fibrosis grades regressed over time in most remission patients but remained high or recurred in relapsed patients, linking clonal dynamics to microenvironmental remodeling (**Fig. 1d**).

### In situ detection of donor/host chimerism

To distinguish allogeneic donor immune cells from recipient immune and stromal cells, we established a Xenium-based workflow to detect sex chromosome-defining transcripts and HLA alleles as well as *JAK2* V617F and co-occurring mutations in situ. We designed a 480-transcript panel for the Xenium platform (10x Genomics) combining probes for 380 transcripts from the Xenium Immune Oncology panel with 100 custom probes to define bone marrow and stromal populations (**Extended Data Fig. 1a**). The custom probes included sex chromosome- and HLA allele-specific probes to distinguish donor from recipient cells as well as mutation specific probes for the *JAK2* V617F mutation (**Fig. 1a, Supplementary Table 2-4**). All experiments utilized multimodal cell segmentation with staining for nuclei (DAPI), cytoplasm (alpha smooth muscle actin, vimentin, 18S RNA), and cell membranes (E-cadherin, ATP1A1, CD45). For a subset of these samples, we also utilized post Xenium immunofluorescence using CD3, CD4, CD8, and CD20 staining to validate cell typing (**Extended Data Fig. 1a**).

We first evaluated whether a spatial readout based on sex chromosome transcripts could track clinical chimerism obtained in bone marrow aspirates and blood. For each biopsy from sex-mismatched transplants, we quantified Y-chromosome transcript abundance from select Y chromosome encoded genes (RPS4Y1, DDX3Y, ZFY) relative to XIST, the X inactivation transcript. The resulting measure of Y chromosome bias (calculated as the sum of Y chromosome RNA transcripts / (sum of Y chromosome RNA transcripts + XIST transcripts)) mirrored longitudinal changes in clinical chimerism and highlighted mixed chimerism in relapsing patients (**Fig. 1e-f** and **Extended Data Fig. 2a-c**). Unlike conventional bulk chimerism testing, spatial profiling resolved donor-recipient chimerism by cell type. For example, nearly all residual host bone marrow cells at post-transplant were mesenchymal cells (stromal, endothelial, pericytes, and adipocytes) (**Extended Data Fig. 2d-e**). These data therefore establish the use of spatial single-cell analysis to determine the host or donor origin of cells post-transplant while also identifying their cell types and transcriptional states.

### In situ detection of JAK2 mutant transcripts

Over 50% of patients with MF have a JAK2 V617F mutation^41^ and 87% of patients in this cohort had a JAK2 V617F mutation (27/31 patients). We therefore focused on identification of the JAK2 V617F mutation in the spatial transcriptomic data. Mutation-specific padlock probes were designed such that ligation and rolling circle amplification occurs only when the probe perfectly hybridizes to the mutant base (JAK2 c.1849G>T, corresponding to V617F), enabling discrimination of mutant and WT transcripts (**Extended Data Fig. 2f-g**). We first benchmarked these probes in JAK2 mutant versus WT cancer cell lines. In SET2 cells, which contain a heterozygous JAK2 V617F mutation, JAK2 mutant probes yielded robust signal. By contrast, minimal signal was seen with the JAK2 V617F mutant probes in JAK2 WT human cancer cell lines (K562, SUPT1, MM1S), supporting high specificity (**Fig. 2a**). Moreover, in MM1S cells which lack JAK2 mRNA expression altogether, no signal was seen for either JAK2 WT or mutant probes.

**Fig. 2.**
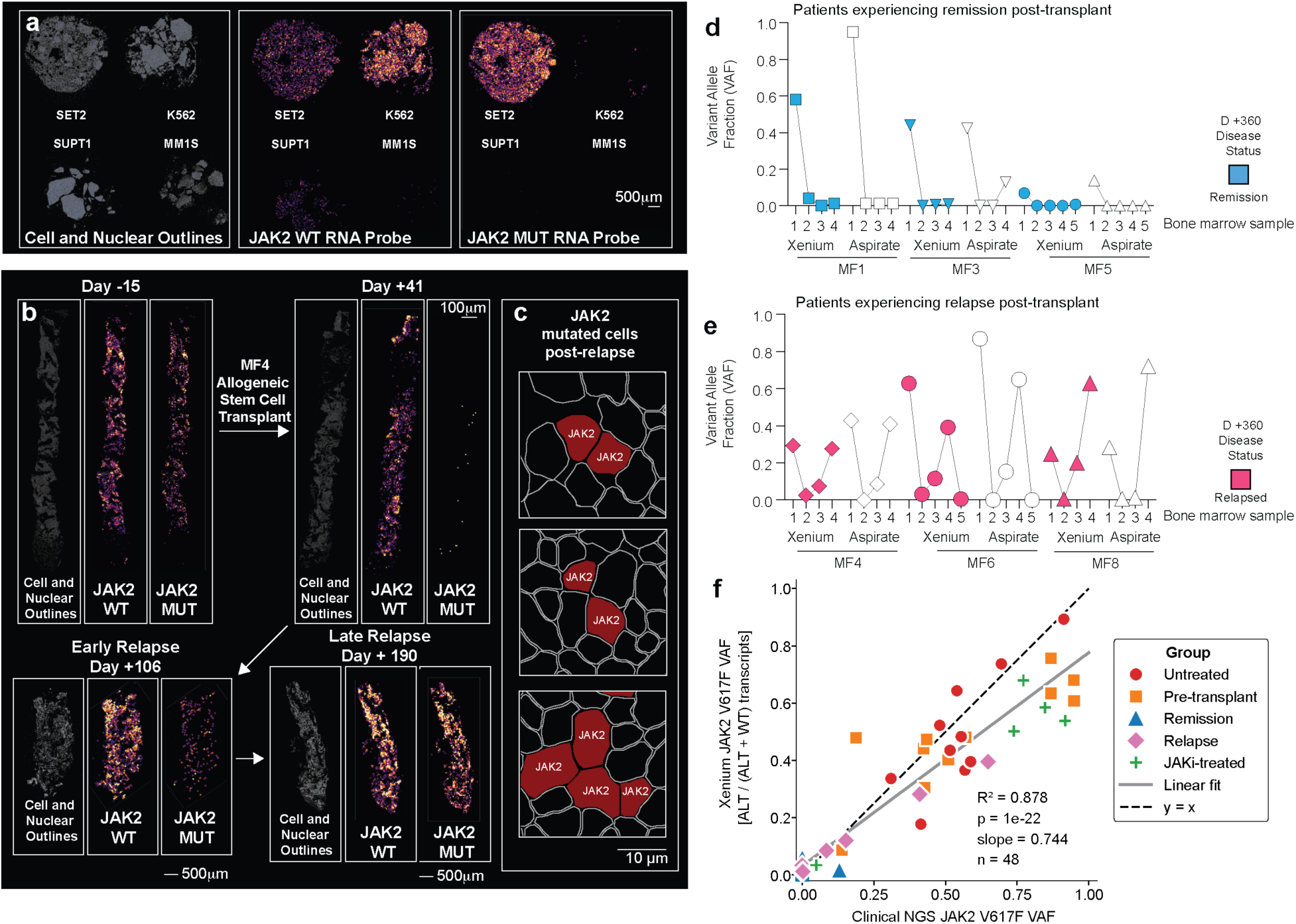
Genotype-informed spatial transcriptomics enables JAK2 V617F mutation detection in situ. **(a)** Xenium in situ detection of JAK2 V617F mutant transcripts in cell lines (SET2 cells are heterozygous JAK2 V617F mutant while K562, SUPT1, and MM1S are JAK2 wild-type). Left, cell and nuclear outlines; middle, JAK2 wild-type (“WT”) probe; right, JAK2 V617F mutant-specific probe (“MUT”). **(b)** In situ detection of JAK2 mutant transcripts in archival myelofibrosis (MF) bone marrow core biopsies before and after allogeneic hematopoietic stem cell transplant (alloHCT). The days indicate time pre- or post-transplant. For patient MF4, columns show cell/nuclear outlines, WT probe, and mutant probe pre-transplant and at post-transplant timepoints. **(c)** High-magnification views of JAK2 V617F mutated cells in MF4 patient marrow sections. Segmentation outlines demonstrate single-cell resolution of mutant clones in situ. **(d)** Longitudinal JAK2 variant allele frequencies (VAFs) within 1-5 individual bone marrow biopsies from three patients cured after alloHCT. Data obtained from bulk clinical next-generation sequencing (NGS) of bone marrow aspirates (“Aspirate”) versus pseudobulk data from in situ Xenium detection. **(e)** As in (d) but for patients with MF relapsing after alloHCT. **(f)** Pearson correlation of clinical NGS (x-axis) versus Xenium (y-axis) derived VAFs for JAK2 V617F, points colored by different patient groups and show correlation samples (R² = 0.878, P = 1×10⁻²², slope=0.744 for the linear regression, mixed effects model slope 0.74).

Following evaluation of custom JAK2 V617F mutant probes in cell lines, we applied these probes to patient biopsies. In bone marrow core biopsies multimodal cell segmentation allowed assigning JAK2 mutant transcripts to individual cells (**Fig. 2b-c**). Timepoint-matched clinical targeted next-generation sequencing (NGS) from bone marrow aspirates and blood were compared to Xenium profiling of tissue and demonstrated tightly correlated JAK2 V617F variant allele frequencies (VAFs) over time (**Fig. 2d-f**). In remission patients (**Fig. 2d**), both NGS and Xenium showed clearance of JAK2-mutant cells after alloHCT, whereas in relapsed patients the JAK2-mutant clone persisted or re-emerged after transient reduction (**Fig. 2e**). Across patient samples, Xenium-measured JAK2 V617F VAFs correlated with clinical next generation targeted DNA sequencing VAFs by both linear (slope = 0.74, R^2^ = 0.878, p < 0.0001) and mixed effect modeling with random intercepts ((slope = 0.72, p < 0.0001); **Fig. 2f**)), validating quantitative accuracy (**Extended Data Fig. 2h-i**). As one example, we detected JAK2 mutant transcripts in the bone marrow biopsy pre-transplant and observed clearance of mutant transcripts in the same patient’s post-alloHCT sample (**Fig. 2b**). We then noted re-appearance of mutations for this patient, initially at low level then at higher level at the time of clinical relapse (**Fig. 2b**). These data establish that Xenium with custom mutation probes sensitively and specifically detects certain driver mutations in FFPE bone marrow (**Fig. 2c**) tissue and tracks their clearance after alloHCT.

### Spatial atlas of the MF bone marrow reveals lineage-resolved architecture

Having established that our spatial platform can discriminate host from donor cells and detect JAK2 V617F mutations in situ, we next sought to characterize the cellular composition of bone marrow in patients with MF. After quality control, segmentation, and integration of the entire 70 sample cohort (**Extended Data Fig. 1a** and **Supplementary Table 5**), Leiden clustering and marker-based annotation defined 29 cell-type populations among 4.7 million cells (**Fig. 3a**, **Extended Data Fig. 3a-c, Extended Data Fig. 4, Supplementary Table 4**). Importantly, independent protein staining (for CD45, CD3E, CD4, CD56, CD20, αSMA, and vimentin proteins) closely mirrored RNA-based annotations of T cells, NK cells, B cells, and stromal compartments (**Extended Data Fig. 3b–c**).

**Fig. 3.**
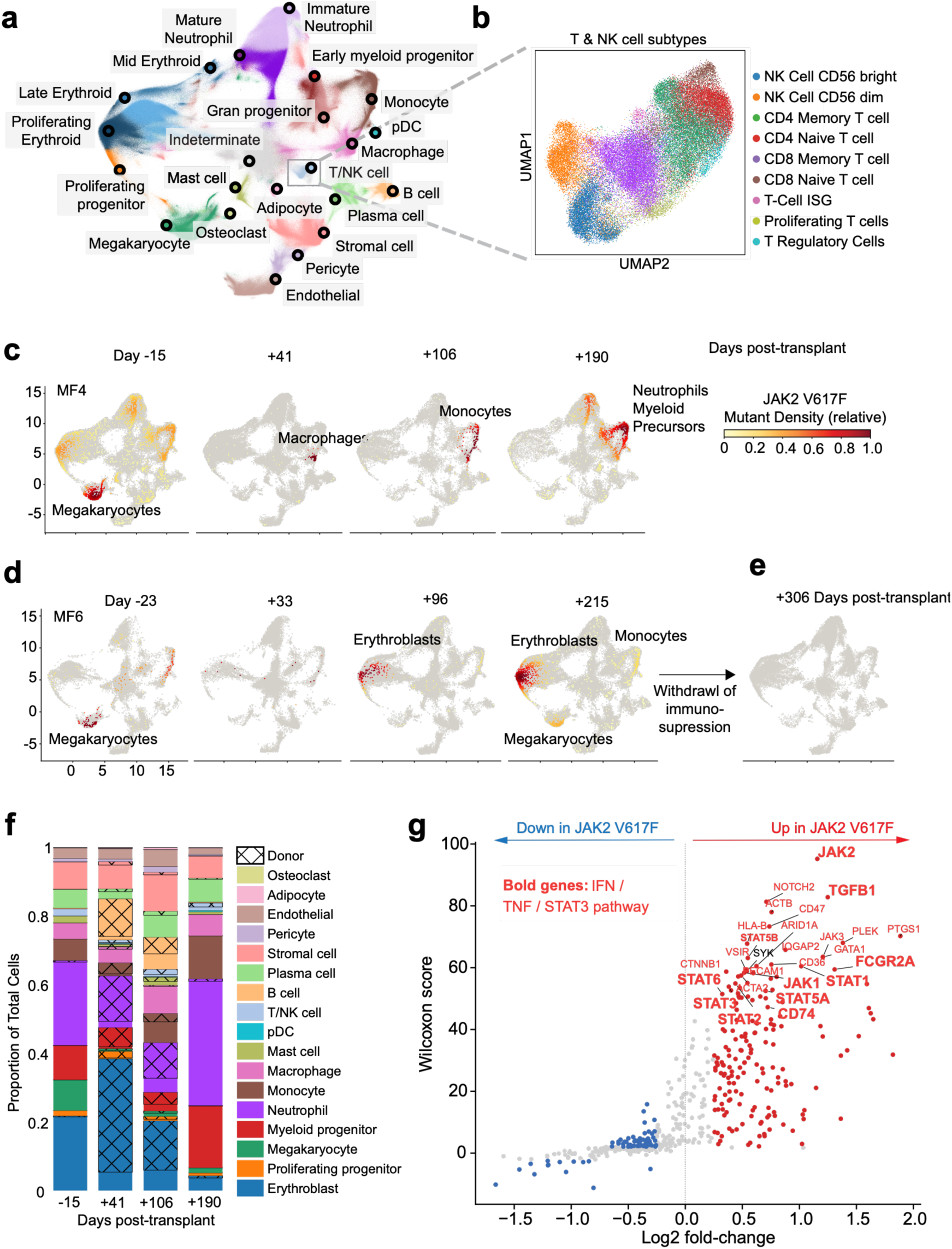
Cell-type specific impact of the JAK2 V617F mutation in bone marrow in situ and tracking of mutations at relapse. **(a)** UMAP of all ∼4.67 million quality-controlled cells in dataset colored by cell type. **(b)** Zoomed in UMAP of the T- and natural killer (NK)-cell compartment with refined subclusters annotated. Abbreviations: ISG: interferon-stimulated gene. **(c)** Spatial density maps of JAK2 V617F–mutant cells overlaid on the UMAP from (a) in longitudinal samples from a relapsing patient (MF4). Pre-transplant (day (D) -15), day 41 (D+41), D+106 (relapse), and D+190 biopsy samples are shown. **(d)** As in (c) but for a relapsing patient (MF6) who achieved durable disease control after withdrawal of immunosuppression (“graft-versus-myelofibrosis”). **(e)** As in (c) but for a late post-transplant section from patient MF6 (D+306). **(f)** Stacked bar plots of cell-type composition and donor–host chimerism for MF4 across timepoints. Hashed pattern indicates donor cells. **(g)** Volcano plot of differential gene expression between JAK2 V617F–mutant and JAK2-wild-type cells detected in situ using Xenium across the cohort. Probe-positive cells against all other resolved cells of the patients with at least 50 mutant cells in a section, cell-level Wilcoxon rank-sum test (Benjamini–Hochberg FDR); y axis, Wilcoxon score. Red and blue, FDR < 0.05 and log₂ fold change above 0.25 or below −0.25; bold, interferon (IFN)/TNF/STAT pathway genes.

Coarse cell types identified in this atlas included erythroid cell subsets, myeloid progenitors and mature myeloid cells, lymphoid populations, megakaryocytes, and stromal populations. Importantly, many of these cell types identified in our bone marrow core biopsies, (such as megakaryocytes, endothelial cells, mesenchymal stromal cells (MSCs), pericytes, adipocytes, mast cells, and osteoclasts), are underrepresented in aspirate-based sequencing due to their adherence to bone marrow stroma^29^ (**Extended Data Fig. 4c**). Finally, we were able to further stratify lymphoid cells into CD4^+^ naive or memory T cells, CD8^+^ naive or memory T cells, T regulatory cells, CD56 dim or bright NK cells, plasma cells, and plasmacytoid dendritic cells (**Fig. 3a-b** and **Extended Data Fig. 4a-b**).

We next mapped JAK2 V617F transcripts to annotated cell types in serial biopsies after allo-HCT and found that, among patients who relapsed, distinct JAK2-mutant lineages can persist or expand at relapse. In patient MF4, pre-transplant mutant transcripts were detected primarily in megakaryocytes, but post-transplant relapse mutant transcripts were distributed across myeloid progenitor, monocyte, and macrophage lineages, suggesting clonal expansion at relapse from a myeloid stem or progenitor cell. In contrast, patient MF6 also entered transplant with the JAK2 mutant disease most apparent in a residual population of megakaryocytes but then relapsed with a high frequency of JAK2 mutant erythroid-lineage cells (**Fig. 3c-f**). In this patient, withdrawal of immunosuppression was associated with durable disease control, with near-complete loss of JAK2-mutant signal in tissue by day 306, consistent with potential de-repression of GvMF immune response (**Fig. 3e**).

Beyond the JAK2 mutant cell types associated with relapse post-alloHCT, we also integrated JAK2 genotyping with cell typing to identify potential cell-type specific transcriptional effects of the JAK2 mutation. Differential expression analysis comparing JAK2 mutant probe positive versus JAK2 mutant probe-negative cells across the cohort confirmed upregulation of canonical JAK/STAT signaling genes (STAT1, STAT5B, STAT3, JAK1), interferon/inflammatory genes (IRF1, CD74, HLA-B), and TGFB1 in mutant cells (**Fig. 3g**).

### Unsupervised spatial niche analysis identifies outcome-associated microenvironments

To move beyond pairwise cell comparisons and capture emergent tissue-level states, we next sought to identify niches of interacting cells. To this end, we defined spatial niches as the local cell-type composition within a 50-µm radius around each cell and applied k-means clustering to centered-log-ratio (CLR) transformed neighborhood vectors (see **Methods**).^42^ To capture fine local structure, niches with similar cell types were merged by Ward hierarchical clustering into eight niche groups with distinct cell-type compositions (K-means was run at k = 20; **Fig. 4a-c, Extended Data Fig. 5**).

**Fig. 4.**
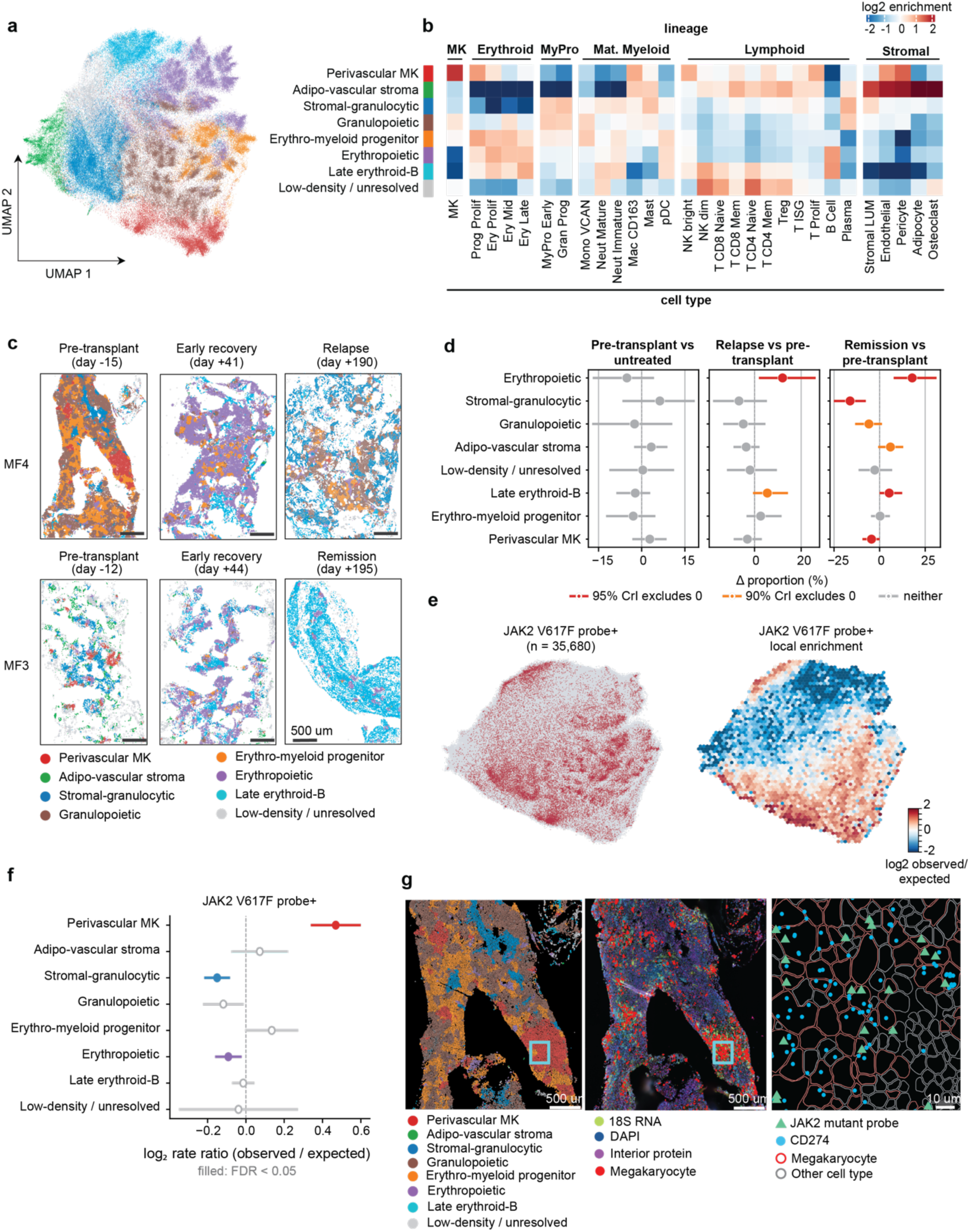
Spatial niches in the bone marrow from patients with myelofibrosis and enrichment of JAK2 V617F-mutant cells in perivascular megakaryocyte niches. **(a)** UMAP of neighborhood composition for 200,000 randomly sampled cells with at least 10 neighbors, colored by niche group. Niches were defined from the cell-type composition within 50 µm of each cell (Methods; Extended Data Fig. 5). **(b)** Heatmap of enrichment of cell types within each niche expressed as the log₂ ratio of each cell type’s fraction within the group to its fraction among all cells, grouped by lineage. Abbreviations: MK, megakaryocyte; Prog Prolif, proliferating progenitor; Ery Prolif/Mid/Late, proliferating, mid-stage and late erythroblast; MyPro, myeloid progenitor; Gran Prog, granulocyte progenitor; Mat., mature; Mono VCAN, VCAN⁺ monocyte; Neut, neutrophil; Mac CD163, CD163⁺ macrophage; pDC, plasmacytoid dendritic cell; NK bright/dim, CD56bright/CD56dim NK cell; Mem, memory; Treg, regulatory T cell; T ISG, interferon-stimulated T cell; T Prolif, proliferating T cell; Stromal LUM, CXCL12⁺ lumican⁺ (LUM) stromal cell. **(c)** Representative images of niche groups in serial biopsies from a patient who relapsed after alloHCT (MF4) and a patient in remission (MF3). Scale bars, 500 µm. **(d)** Niche-group composition by disease stage from a Dirichlet-multinomial model of cell counts per section (65 sections from 26 patients with 16 pre-transplant, four relapsed, and seven remission patients). Points, posterior mean difference in expected proportion; lines, 95% credible interval; red and orange, 95% and 90% credible intervals exclude zero. Rows are ordered by total variation across all disease groups. **(e)** Niche UMAP for the 47 sections of JAK2 V617F-mutant patients (25 patients): cells of (a) plus all other cells with at least 10 neighbors, projected onto the layout (3,154,403 cells). Left, in red, cells with at least one JAK2 V617F mutant-probe transcript (n = 35,680). Right, their local enrichment in hexagonal bins (at least 30 cells), log₂ observed/expected, with expected equal to the bin’s cell count times the overall probe-positive fraction. **(f)** Enrichment of JAK2 V617F probe-positive cells per niche group among megakaryocytes, erythroid, and myeloid cells in disease-active sections from JAK2 V617F-mutant patients (33 sections, 21 patients). Groups with at least 50 such cells in a section were included; Poisson generalized estimating equation with sections clustered by patient (Methods). Points, log₂ ratio of observed to expected; lines, 95% confidence interval; filled, Benjamini–Hochberg FDR < 0.05. **(g)** Representative images of a pre-transplant section from patient MF4 of a niche map (left), morphology and segmentation stains with megakaryocytes in red (middle), and magnification of the boxed region showing JAK2 V617F mutant-probe and CD274 transcripts in megakaryocytes (right). Scale bars, 500 µm and 10 µm.

We next compared niche-group proportions across disease states with a Dirichlet-multinomial model that fits all eight groups together with a patient random effect (**Fig. 4d**, **Methods**). No niche group differed significantly between untreated and pre-transplant samples, though the Stromal-granulocytic niche (marked by depletion of erythroid precursors and enrichment of early myeloid and stromal cells) and Perivascular MK niche (composed of MKs, bright NK cells, and endothelial and pericyte cells) were more enriched pre-transplant. In both relapse and remission, relative to pre-transplant, Erythropoietic and Late erythroid-B niches (marked by erythroid progenitors, with the latter also including T, B, and dim NK cells) were increased, likely representing recovering hematopoiesis in the acute post-transplant period. Remission was additionally marked by depletion of Stromal-granulocytic and Perivascular MK niches, suggesting that these are key niches in persistent disease. For example, in patients MF4 and MF3, pre-transplant tissue is marked by islands of Perivascular MK niche cells (**Fig. 4c**, red). Both patients demonstrated increased Erythropoietic and Late erythroid-B niches early in transplant recovery, however while MF3 continued to be dominated by erythroid niches at ∼6 months post-transplant, MF4 at this point had recurrence of Perivascular MK and Erythro-myeloid progenitor niche cells surrounded by Stromal-granulocytic (**Fig. 4c**, dark blue) niche cells.

To determine whether JAK2-mutant clones were concentrated in specific niches, we overlaid the distribution of JAK2 V617F positive cells upon the niche group UMAP and noted overlap of JAK2 mutant cells with Perivascular MK and Erythro-myeloid progenitor niche regions (**Fig. 4e**). We then modeled the observed number of probe-positive cells in each niche group with the number expected from each section’s overall rate. Mutant cells were enriched in Perivascular MK niches (log_2_ rate ratio 0.47, FDR < 0.001) and mildly depleted from Stromal-granulocytic and Erythropoietic niches (**Fig. 4f**). These data indicate that disease remission post-alloHCT for MF is associated with significant reduction of the mutant-rich Perivascular MK niche. We additionally identify the Stromal-granulocytic niche as negatively correlated with remission despite being relatively depleted of mutant cells. Potentially consistent with enrichment at relapse, the Perivascular MK niche was associated with high expression of CD274 (PD-L1). As an example, in the Perivascular MK niches of patient MF4 pre-transplant, clusters of JAK2 mutant megakaryocytes with abundant CD274 expression overlapped within Perivascular MK niches (**Fig. 4g**).

### Clone-zone imputation expands mutant territories and highlights immune evasion programs

While the relative abundance of JAK2 V617F mutant-specific Xenium probes accurately recapitulates the clinically determined variant allele frequencies from cells aspirated from the bone marrow, there are many tissue sections where hematopoietic cells were not labeled by either JAK2 WT or mutant probes despite being expected to have a high frequency of the JAK2 mutation (**Fig. 5a,b** and **Extended Data Fig. 6a**). We therefore developed a spatial imputation method to increase the sensitivity of mutant calling based on the assumption that the immediate progeny of a cell will share its lineage and be spatially colocalized, together comprising a zone of clonal hematopoiesis or “clone zone.” In this method, a megakaryocytic, erythroid, or myeloid cell was assigned to a clone zone when, among its 100 nearest neighbor cells, at least 15 were of its own type and the probe-positive rate among those same-type neighbors was at least three times the background rate of that cell type in patients without the mutation (see **Methods** and **Fig. 5a**). This approach recovered JAK2 mutant clone zones in regions of tissue with very sparse foci of JAK2 mutant probes (where it is expected that there would be far more JAK2 mutant cells than detected by the presence of the mutant probe). As an example, in patient MF3’s pre-transplant sample, 427 JAK2 mutant probe positive cells were joined by 2,713 imputed JAK2 mutant clone zone cells (**Fig. 5c**). Across the cohort, the method identified 272,051 clone-zone cells, representing 8.5 times the probe-positive population, but still remained conservative, on average underestimating bulk NGS VAF-inferred disease burden by about three-fold (see **Methods, Extended Data Fig. 6a,b**).

**Fig. 5.**
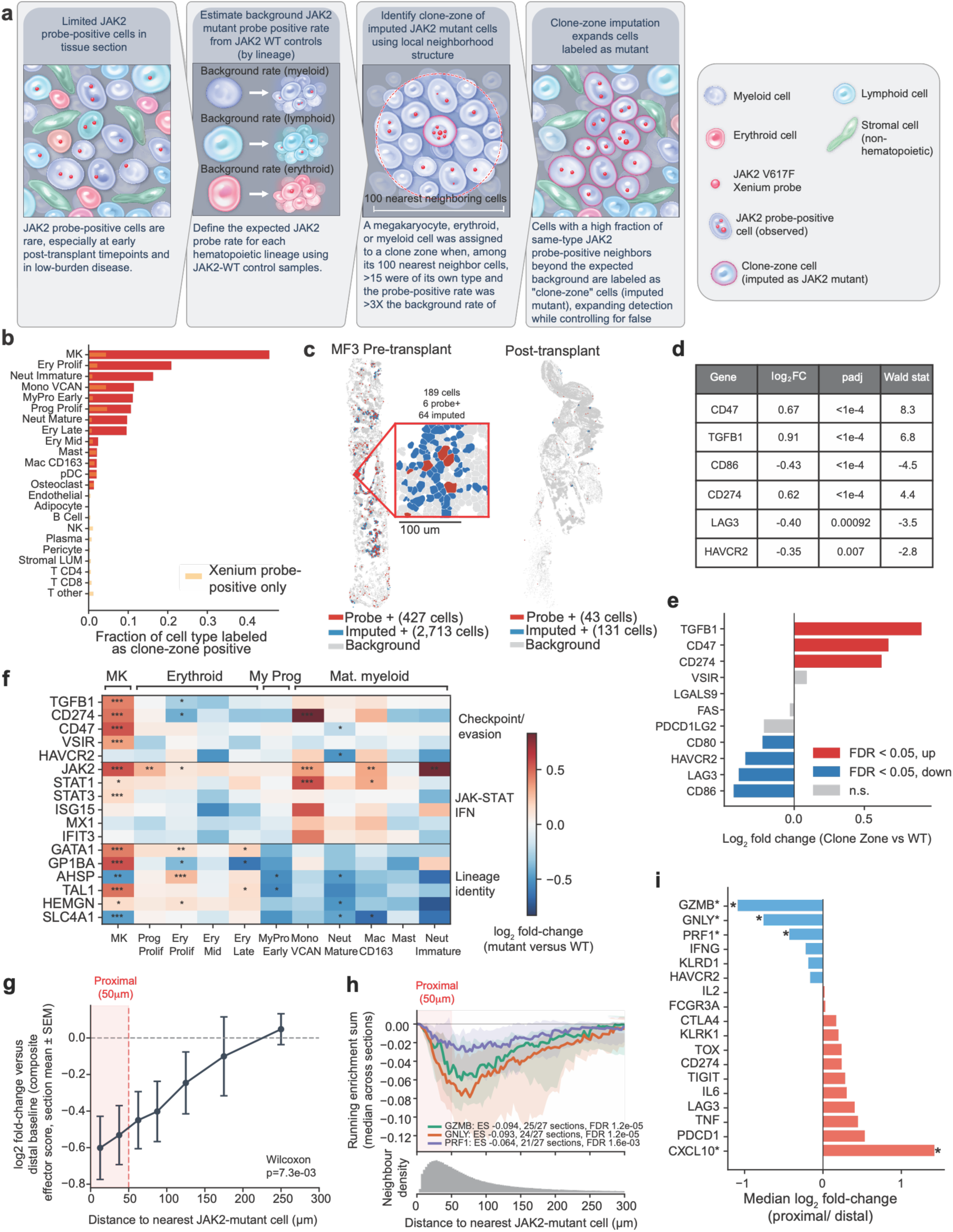
Clone-zone imputation and distance-dependent suppression of cytotoxic effector programs near JAK2 V617F-mutant cells. **(a)** Schematic of method for imputing JAK2 mutant cells. Sparse detection of JAK2 mutant RNAs can be augmented by calculating the lineage specific JAK2 mutant background probe frequency in JAK2 wild-type samples. Cells both in proximity to similar lineage, JAK2 mutant cells and also with probe rates greater than background are imputed as mutant cells (a term we refer to as “clone zone” positive). This method thereby allows for faithful expansion of mutant cell labeling without a significant increase in false positive rate. **(b)** Fraction of each resolved cell type labelled clone zone (red) in disease-active sections of JAK2 V617F-mutant patients (untreated, JAK-inhibitor treated, pre-transplant, relapse), with the fraction labelled by the mutant probe alone (orange). Clone-zone cells are probe-positive and imputed megakaryocytic, erythroid and myeloid cells (Methods). **(c)** Probe-positive (red), imputed clone-zone (blue) and other cells (grey) in pre-transplant (left; 427 probe-positive, 2,713 imputed) and remission (right; 43 and 131) sections of patient MF3. Inset scale bar, 100 µm. **(d)** The six immunomodulatory genes with the largest absolute Wald statistic for JAK2 mutant clone-zone versus JAK2 clone zone wild-type in (e). **(e)** Log₂ fold change of immunomodulatory genes in JAK2 mutant clone-zone versus JAK2 clone zone wild-type megakaryocytic, erythroid, and myeloid cells, pseudobulk DESeq2 with section as a covariate (Methods). Red and blue, FDR < 0.05 up and down; grey, not significant. **(f)** Heatmap of differentially expressed genes in clone-zone versus other cells of the same type in JAK2 V617F-mutant patients. Pseudobulk DESeq2 within each cell type with section as a covariate, so each fold change is a within-section difference (see **Methods**); of the 12 cell types tested, granulocyte progenitors, with no significant genes, are not shown. Color, log₂ fold change; *FDR < 0.05, **FDR < 0.01, ***FDR < 0.001. Genes are grouped by program. **(g)** Left, composite cytotoxic score (mean log-normalized granzyme B (GZMB), granulysin (GNLY), and perforin (PRF1)) of probe-negative T and NK cells by distance to the nearest probe-positive cell, in sections as in (i). For each section and distance bin (≥5 cells), the log₂ ratio of the mean score to the section’s distal baseline (200–500 µm) is shown as mean ± SEM across sections. Wilcoxon signed-rank test of the 0–50 µm ratio across 26 sections. **(h)** Proximity enrichment of GZMB, GNLY, and PRF1 in untreated, pre-transplant and relapse sections with ≥50 probe-positive cells (27 sections). Running enrichment of each gene along cells ranked by distance to the nearest probe-positive cell (Methods); negative values, lower expression close to mutant cells. Lines, median across sections; shading, interquartile range. The enrichment score (each section’s signed peak) was tested against zero across sections (Wilcoxon signed-rank test, Benjamini–Hochberg FDR across genes); the key gives the median score, sections with negative scores, and FDR. Below, distribution of those cells’ distances. Shaded band, proximal zone (≤50 µm). **(i)** Differential gene expression of T and NK cells < 50 µm (proximal) versus > 150 µm (distal) of the nearest JAK2 mutant probe-positive cell, in untreated, pre-transplant, and relapse sections with ≥20 probe-positive cells (28 sections). Pseudobulk DESeq2 with section as a covariate (Methods). Bars, log₂ fold change proximal/distal; *FDR < 0.05. Negative values, lower expression in T and NK cells near mutant cells.

To assess how well clone-zone imputation worked as a faithful amplifier of JAK2 V617F signal, we compared the detection rate, cell type, and niche distribution of cells annotated as JAK2 mutant based on our imputation method versus those cells that are JAK2 mutant Xenium probe positive and hematopoietic cells carrying host-specific probes in post-transplant sections from sex-mismatched transplants (i.e. residual disease cells). Clone-zone cells closely correlated with total section-level JAK2 V617F Xenium probe-positive cells across disease groups and shared a similar cell type composition (**Fig 5b** and **Extended Data Fig.** 6b). Clone-zone cells were also disproportionately enriched among host cells, confirming that imputation selectively captured patient-derived clonal cells and not donor-derived cells (**Extended Data Fig. 6c**). Host cells and imputed JAK2 mutant cells also shared similar spatial niches. Host cells were over-represented relative to donor cells in Perivascular MK, Adipo-vascular stroma and Stromal-granulocytic niches and under-represented in Erythropoietic and Late erythroid-B niches (**Extended Data Fig. 6d**). Clone-zone cells were most enriched in Perivascular MK niches and depleted from Erythropoietic and Late erythroid-B niches (**Extended Data Fig. 6e**). When both enrichments were computed on the same 15 post-transplant sections from six patients, they were correlated across the eight niche groups (Pearson r = 0.88, P = 0.004; **Extended Data Fig. 6f-g**), indicating that clone-zone imputation accurately captures the spatial localization patterns of diseased cells. Adipo-vascular stroma niches were the exception and were enriched among host cells but depleted in clone-zone cells, likely reflecting that stromal cells are non-mutated yet remain host-derived after transplant.

Differential gene expression analysis comparing clone-zone cells across cell types (**Fig. 5d-e**) or stratified within the same type revealed coordinated upregulation of checkpoint and immune-evasion genes (*TGFB1, CD274, CD47, HAVCR2, VSIR, LGALS9*), JAK-STAT and interferon-response programs (*JAK2, STAT1, ISG15, MX1*), as well as lineage-identity genes consistent with skewed erythromegakaryocytic output in clone zone cells (**Fig. 5f** and **Extended Data Fig. 7a**). These effects were most pronounced in megakaryocyte and monocyte/macrophage lineages, where clone-zone megakaryocytes showed higher expression of *TGFB1*, *CD274*, *CD47* and *VSIR*, VCAN⁺ monocytes of *CD274* and macrophages of *LGALS9*, each together with *JAK2* and *STAT1*, compared with cells of the same type outside clone zones (**Fig. 5f** and **Extended Data Fig. 7b**). Visualization of direct JAK2 mutant probe signal positive cells and CD274 confirmed their co-expression in megakaryocytes (**Fig. 4g** and **Fig. 6a**).

**Fig. 6.**
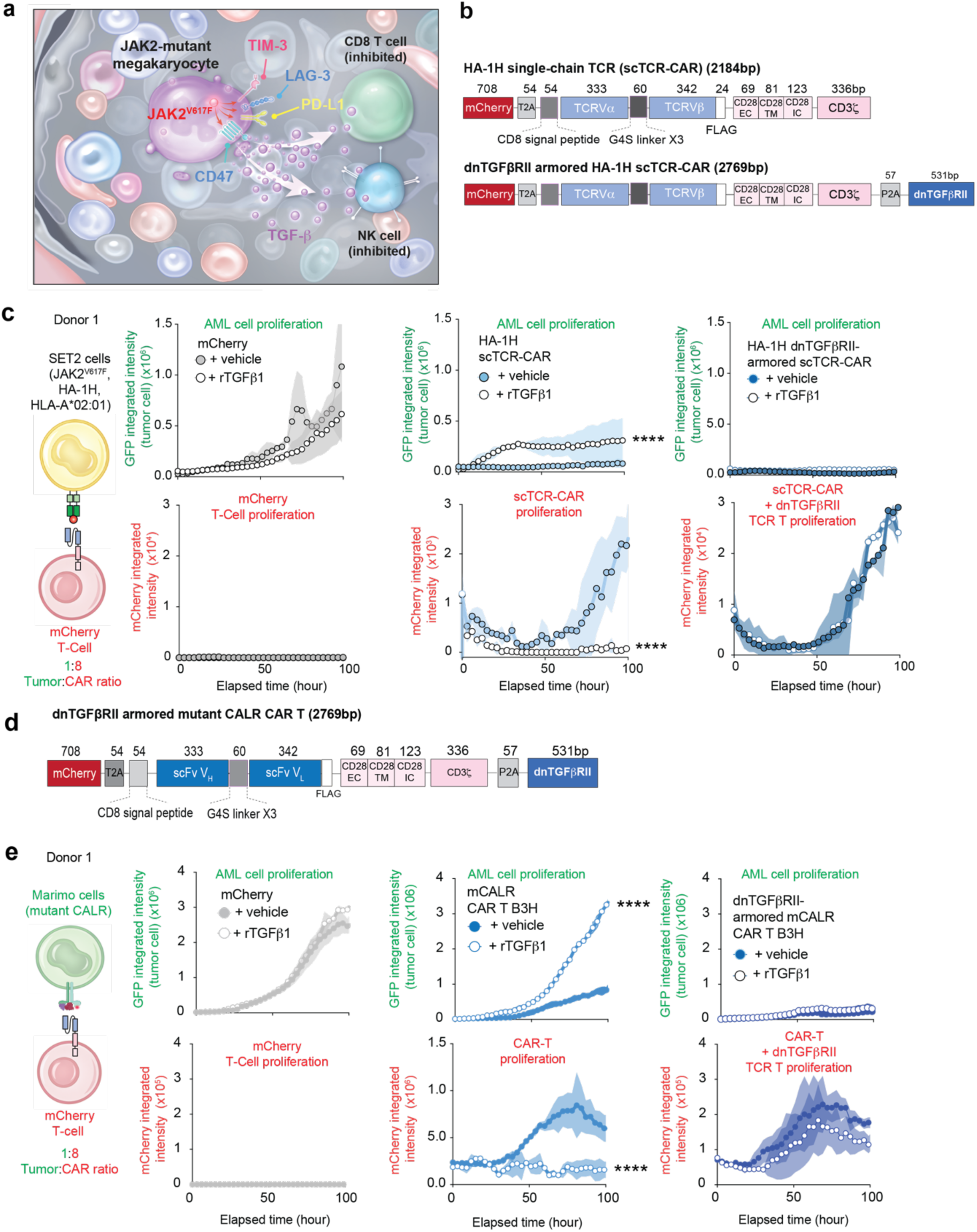
Overcoming immunosuppressive environment of myelofibrosis bone marrow by armoring antigen-specific engineered T cells with a dominant-negative TGFβ receptor II (dnTGFβRII). **(a)** Schematic of JAK2 mutant megakaryocytes associated with perivascular MK niche, expressing elevated checkpoint molecules and driving TGFB mediated immunosuppressive microenvironment through suppression of NK and T cell effector function. **(b)** Schema of single chain TCR-CAR (scTCR-CAR) targeting the HLA-A*02:01 minor histocompatibility antigen HA-1H (top) and a version of the same scTCR-CAR with dnTGFβRII armor (bottom). **(c)** Growth of GFP-labeled SET2 cells (which are naturally HLA-A*02:01+ with the HA-1H genotype and contain an endogenous *JAK2* V617F mutation; top) in co-culture with mCherry-labeled T cells (bottom) in the absence or presence of rTGFβ1 (10ng/ml). T cell groups included mCherry negative control (left), scTCR-CAR against HA-1H (middle), or scTCR-CAR against HA-1H with dnTGFβRII armor (right). Cells were cultured at a ratio of 1:8 tumor:effector cells. Tumor GFP^+^ (top) and T cell mCherry^+^ (bottom) areas were measured using Incucyte live cell imaging. Mean±SD (indicated by shaded area) shown. Data are from technical duplicate using T cells from a single donor. Additional donor replication is shown in **Extended Data** Fig. 10c. Mean±SD shown.Two-way ANOVA with Dunnett post hoc test. ****p-value<0.0001. **(d)** Schema of CAR targeting mutant calreticulin (mCALR) with dnTGFβRII armor. **(e)** Growth of GFP-labeled Marimo cells (which contain a naturally occurring *CALR* mutation; top) in co-culture with mCherry-labeled T cells (bottom) in the absence or presence of rTGFβ1 (10ng/ml). T cell groups included mCherry negative control (left), mCherry-labeled CAR T cells targeting mCALR (middle), or mCherry-labeled CAR T cells targeting mCALR with dnTGFβRII armor (right). Cells were cultured at a ratio of 1:8 tumor:effector cells. Tumor GFP^+^ (top) and T cell mCherry^+^ (bottom) areas were measured using Incucyte live cell imaging. Data are from technical duplicate using T cells from a single donor. Additional donor replication and additional T:E ratios are shown in **Extended Data** Fig. 11. Mean±SD (indicated by shaded area) shown. Two-way ANOVA with Dunnett post hoc test. ****p-value<0.0001.

### Immune effector depletion near mutant clones and TGFβ-linked suppression

We next examined how immune effector programs vary as a function of distance from JAK2 mutant cells. Using JAK2 probe-positive cells as reference points, we compared the expression of curated cytotoxic, exhaustion, and inflammatory genes in T and NK cells proximal (<50um) versus distal (>150um) to the nearest mutant cell (**Fig. 5g-i**). Across T and NK cells, cytotoxic effectors including granzyme B, granulysin, and perforin were significantly depleted in cells located within 50 µm of a mutant cell relative to distal cells, while the inflammatory chemokine CXCL10 was enriched on the same proximal cells (**Fig. 5i**). Exhaustion and checkpoint markers (LAG3, TIGIT, PDCD1, HAVCR2) and TNF did not differ significantly.

In T and NK cells, a composite cytotoxic effector score (combined expression of granzyme B, granulysin, and perforin) was lowest next to mutant cells and rose with distance (median log₂ fold change −0.43 within 50 µm relative to 200–500 µm; P = 0.007, 26 sections). The deficit was no longer detectable beyond about 200 µm, consistent with a short-range suppressive gradient (**Fig. 5g-h**).

### Evaluation of immune effector cells and stroma associated with relapse post-alloHCT

We next evaluated how immune and stromal programs associated with JAK2-mutant burden change across disease states and whether specific features distinguish patients who relapse after alloHCT from those who remain in remission. Natural killer (NK) cell composition around JAK2 mutant cells shifted from CD56^dim^ cytotoxic subsets toward CD56^bright^ populations in disease-active samples, particularly in post-transplant relapse. This finding suggests preferential recruitment or retention of less cytotoxic NK subsets in mutant-rich regions^43^ (**Extended Data Fig. 8a-b**). Differential proximity analyses showed that CD56^bright^ NK cells were more likely than CD56^dim^ NK cells to reside within 50 µm of mutant cells in relapse (+9.1 percentage points), a larger bias than in untreated (+3.8) or pre-transplant marrows (+1.7; relapse versus pre-transplant P = 0.006) (**Extended Data Fig. 8a-d)**.

### JAK2 mutant megakaryocytes exhibit combinatorial immune-evasion gene expression at relapse

Given the enrichment of immune regulatory transcripts in JAK2 mutant megakaryocytes and their depletion in patients who achieve remission post-transplant, we next examined whether disease state was associated with coordinated expression of multiple immune evasion genes. Using a panel of genes encoding immune checkpoints (such as PD-L1, VISTA, and CD47, amongst others) we quantified the number of distinct genes expressed per cell and characterized their co-expression patterns. Across JAK2 mutant imputed myeloid cells and megakaryocytes, the proportion of cells expressing at least one immune checkpoint increased from 55% in patients with untreated MF to 83% after relapse (**Extended Data Fig. 9a-d**). The mean number of checkpoint genes per cell differed across untreated, pre-transplant, and relapse sections and was highest at relapse (Kruskal-Wallis P = 0.011, 33 sections; **Extended Data Fig. 9e**). For comparison, 83% of clone-zone myeloid cells expressed at least one checkpoint gene at relapse (n=67,726 cells) versus 54% of myeloid cells outside clone zones in remission post-alloHCT (n=404,257 cells). At relapse, JAK2-mutant megakaryocytes with concurrent expression of the immune checkpoints CD47, VSIR, and CD274 comprised the largest fraction of mutant megakaryocytes (**Extended Data Fig. 9f**). Representative spatial images localized cells with differing checkpoint gene burdens within intact marrow tissue and identified mutant megakaryocytes within these populations (**Extended Data Fig. 9g**). The proportion of JAK2-mutant megakaryocytes expressing three or more checkpoint genes rose from 15% in untreated patients to 29% in relapse samples (**Extended Data Fig. 9h**). Together, these findings identify a relapse-associated immune-evasion transcriptional phenotype in JAK2-mutant megakaryocytes, characterized by co-expression of multiple immune inhibitory mediators.

### TGFβ armoring of engineered T cells overcomes the immunosuppressive environment

The immune-evasion phenotype of JAK2 mutant megakaryocytes together with their elevated TGFB1 expression and the reduced cytotoxicity of CD8 T cells and NK cells near mutant cells prompted us to test whether resistance to TGFβ could enhance the activity of engineered T cells. Specifically, we sought to evaluate if introducing a dominant-negative TGF-β receptor II (dnTGFβRII) into HA1 TCR-T cells could rescue anti-tumor cell killing in the presence of TGF-β.

The use of dnTGFβRII armoring of CAR T cells has been previously shown in preclinical models to block TGFβ signaling and preserve CAR T function in vitro in the presence of suppressive levels of TGFβ.^34,44^ Moreover, dnTGFβRII armored CAR T cells have been evaluated in early phase clinical trials of CAR T cells for patients with hepatocellular carcinoma^35^ and prostate cancer.^34^ We therefore set out to test this approach in T cells targeting antigens relevant for MF patients, including minor histocompatibility antigens and the shared neoantigen from mutant CALR.

One basis for the efficacy of alloHCT are the mismatches in HLA-presented antigens that arise from single nucleotide polymorphisms (SNPs) which differ between host and donor. These so-called minor histocompatibility antigens (or “MiHAs”) contribute to the immune response in the graft versus MF effect. The first described MiHA was derived from a SNP (RS_1801284) encoding a 9 amino acid peptide (VL**<u>H</u>**DDLLEA) that tightly binds MHC class I allele HLA-A*02:01.^45^ This is a MiHA termed HA-1H as the allelic counterpart (VL**<u>R</u>**DDLLEA; “HA-1R”) has insufficient binding to MHC class I. T cells engineered to express a T cell receptor (TCR) targeting HA-1H^46^ are being evaluated clinically to treat patients with a variety of blood cancers experiencing relapse post-alloHCT.^46^ We recently developed a modified version of this TCR termed a “TCR-CAR” as it utilizes a single-chain TCR derived from the variable regions of TCRa and b chain targeting HA-1H grafted onto a second-generation CAR^36^ (**Fig. 6b**). This TCR-CAR exhibits more potent anti-leukemic activity than a conventional full-length HA1-targeting TCR as demonstrated in our prior study.^36^

Here we validated the activity of our HA-1H TCR-CAR against JAK2 V617F-mutant SET2 AML cells which naturally express HA-1H presented by endogenous HLA-A*02:01. While HA-1H TCR-CAR T cells were effective at killing SET2 cells across a range of effector:tumor ratios and using T cells from multiple donors, the proliferation and anti-leukemic activity of HA-1H TCR CAR cells was strongly suppressed by exogenously administered TGF-β (**Fig. 6c** and **Extended Data Fig. 10a**). This was evident by Incucyte live cell imaging over time to measure the proliferation of both the SET2 cells (labeled by GFP and luciferase) as well the TCR-CAR T cells (labeled by mCherry). To overcome this repressive effect of TGF-β we incorporated a dnTGFβRII cDNA into the HA-1H TCR-CAR via P2A linker (**Fig. 6b**). Importantly, we found that dnTGFβRII armoring rendered the HA-1H TCR-CAR T cells insensitive to exogenous TGFβ across T cells from two donors (**Fig. 6c** and **Extended Data Fig. 10**).

Beyond MiHA targeting TCR-CAR T cells, there is increasing interest in developing immunotherapies targeting the shared cell surface neoantigen created by CALR mutations, which are the second most common driver mutation in MF. This includes development of vaccines^47,48^, monoclonal antibodies^49^, CD3 bispecific antibodies, and CAR T cells^37–39^ targeting the shared cell surface neoantigen created across the mutations in CALR seen in patients. We therefore sought to evaluate if dnTGFβRII armoring could improve the activity of CAR T cells targeting mutant CALR (mCALR). To accomplish this, we first converted the Fab sequences from two recently described monoclonal anti-mCALR antibodies referred to as clone B3^50^ and clone 74^51^ into single-chain variable fragments (scFvs) (**Extended Data Fig. 11a)**. Each CAR consisted of the anti-mCALR scFv, a CD28 transmembrane domain, and intracellular signaling domains from CD28 and CD3z. Constructs were cloned into a gammaretroviral vector where CAR expression was linked to mCherry via a T2A sequence (mCherry-T2A-scFv-CD28-CD3z) (**Fig. 6d**). For each antibody, we generated a corresponding CAR with the scFv in both heavy-light and light-heavy orientations. This created a total four candidate CARs for initial evaluation (CAR constructs “B3H” and “B3L” derived from antibody clone B3 and “74H” and “74L” derived from mCALR antibody clone 74) (**Extended Data Fig. 11a)**. Our 74H construct matched a recently published CAR-T.^37^ Co-culture of each CAR with GFP-labeled Marimo cells (derived from a patient with a naturally occurring CALR mutation that transformed from ET to AML^52,53^, revealed that clone B3H yielded the most potent tumor cell killing and concomitant antigen-dependent T cell proliferation across independent T cell donors (**Extended Data Fig. 11b**). This same mCALR CAR T cell exhibited effective time-dependent tumor-killing across multiple E:T ratios from two additional T cell donors (**Fig. 6e** and **Extended Data Fig. 11b-c,e**). Here again, however, addition of exogenous TGFβ resulted in near complete abrogation of cell killing (**Fig. 6e** and **Extended Data Fig. 11c-e**). However, introduction of the dnTGFβRII armor into CAR T cells (as was done for the HA-1H TCR-CAR above) increased efficacy of killing, nearly to the level of complete rescue (**Fig. 6e** and **Extended Data Fig. 11d-e**). These data indicate that dnTGFβRII may be useful as a general armor to overcome the suppressive bone marrow microenvironment of myelofibrosis and restore effective anti-tumor T cell immunity.

## DISCUSSION

MF is a progressive disease associated with substantial morbidity and mortality. Although alloHCT is curative in a proportion of patients, relapse remains a major clinical problem. Although several studies have sought to identify clinical factors associated with relapse, there has been a lack of understanding of the biological mechanisms underlying relapse, which has hampered the development of novel therapeutic approaches. Here we establish a genotype-informed framework for studying the bone marrow microenvironment in patients with MF before and after alloHCT. We applied these methods to a cohort of patients with MF that reflected real world outcomes of alloHCT in MF with 4/15 remaining patients (27%) relapsing post alloHCT. By integrating mutation-specific transcript detection with host-donor assignment and niche analysis in bone marrow tissue we have connected clonal identity with tissue architecture and local immune programs. We identified JAK2-mutant megakaryocyte rich environments enriched at relapse following alloHCT that highly express TGFβ1 as well as numerous immune evasion molecules, thereby reducing cytotoxicity of nearby NK and CD8 T lymphocytes. Further, we find that armoring antigen-specific T cells with a dnTGFBRII can preserve anti-tumor T cell activity despite TGFβ exposure. These observations provide a framework for investigating how residual malignant cells and their surrounding tissue environment interact during disease control or relapse after transplantation.

Current clinically utilized measurements of genetic alterations in blood, bone marrow aspirate, and bodily fluids can sensitively identify persistence or re-emergence of an MPN clone. However, routine clinical testing cannot establish which cellular populations harbor mutations or how mutant cells are organized relative to other cell populations in tissue. The use of genotype-informed spatial transcriptomics can therefore extend beyond detecting residual disease post-therapy to defining biological context of persisting mutant cells. Our findings raise the possibility that residual mutant clones may have different outcomes depending on lineage and microenvironmental context. Similarly, current clinical evaluations of host/donor chimerism can identify the frequency of host and donor hematopoietic cells. However, these assays do not provide information on the frequencies of distinct hematopoietic stem and progenitor or immune cell types derived from donor versus host. Future prospective studies of these molecularly informed spatial approaches will be important to test whether integrating mutational and chimerism data with cellular and spatial contexts provide information beyond clinical chimerism and molecular testing after transplantation.

Despite the potential benefits and advances of the genotype-informed spatial transcriptomic approach used here, this method is limited in sensitivity for mutation detection for many genetic alterations. We therefore devised a mutation imputation strategy to address a practical limitation of in situ genotyping, namely that absence of a mutant transcript does not reliably define WT genotype. By incorporating lineage identity, neighborhood structure and background probe rates, we used spatial context and cell type to expand mutant labels to additional cellular populations while controlling for false positives. We were further able to utilize molecular detection of donor versus host chimerism to orthogonally validate this approach and this enabled robust differential expression of mutant versus WT cells within each cellular lineage.

The above technical advances in both direct and imputation detection of the JAK2 V617F mutation enabled us to make new discoveries regarding JAK2 mutant cells directly in bone marrow tissue. The megakaryocyte compartment provides a link between fibrotic remodeling and immune regulation. Prior work has established megakaryocyte-biased hematopoiesis in MF^28^ and implicated megakaryocyte signaling as a driver of bone marrow fibrosis.^15,54^ More recently, spatial proteomic analyses of bone marrow from patients pre- and post-transplant for MF have further revealed that interactions between TGF-β expressing stromal cells and megakaryocytes drive fibrosis deposition in MF.^30^ Our findings extend these prior studies by associating high levels of TGFβ expression as well as combinatorial expression of multiple immune checkpoint genes (including CD47, VSIR, and CD274) to persistence of disease following transplant in patients with MF. Rather than identifying a single dominant immune checkpoint, we find that mutant megakaryocytes simultaneously express multiple inhibitory mediators. These immune-inhibitory megakaryocytes reside in association with JAK2 mutant clone-rich niches suppress local immune cytotoxic function, supporting a model where tissue remodeling and immune restriction are spatially coupled.

Immune proximity analyses reveal that loss of cytotoxic effector function is highly localized around mutant cells within the MF bone marrow microenvironment. This spatially restricted suppression is consistent with short-range paracrine signaling or contact-dependent inhibitory interactions and argues that bulk measurements of T cell exhaustion or NK dysfunction may underestimate the extent of functional impairment within clone-associated niches. Notably, an observation at this resolution is only possible with single cell profiling of intact tissue specimens. These observations of immune function varying within individual marrow sections would be obscured by both bulk and dissociated single cell analysis.

Our studies reveal coordinated upregulation of checkpoint, JAK-STAT, and lineage programs in mutant cells relative to WT neighbors. Importantly we show that effective immunotherapies must not only recognize a malignant target, but they must be accompanied by maintenance of effector activity within a strongly immunosuppressive environment. In our functional studies, TGFβ reduced the activity of both minor histocompatibility antigen- and mutant CALR-directed CAR T cells whereas dnTGFBRII expression rescued anti-tumor immunity.

Here we establish a scalable, clinically compatible platform for genotype-informed spatial profiling of bone marrow core biopsies. The ability to retrospectively analyze archival FFPE tissue, resolve mutant clone geography, and quantify microenvironmental states associated with cure versus relapse creates immediate opportunities for biomarker discovery and patient stratification in MF and related disorders. More broadly, the framework we describe—combining mutation-specific *in situ* genotyping, niche analysis, clone-zone imputation, and immune proximity profiling—should be applicable to other myeloid malignancies and solid tumors where local stromal and immune context critically shape therapeutic response.

## Materials and Methods

### Patient Samples and Study Design

All samples were obtained with informed consent under Memorial Sloan Kettering Cancer Center (MSK) Institutional Review Board approved protocols (#06-107 and #12-245). The cohort comprised: (1) untreated primary MF (MFUT, n=10); (2) JAK inhibitor-treated MF (CTMS, n=5); (3) MF patients undergoing alloHCT (n=16) with serial biopsies spanning pre-transplant (Pre-Tx) and post-transplant timepoints (days +30 through +365. Clinical data included age, sex, HLA typing, driver mutations (JAK2, CALR, MPL) with variant allele fractions from clinical MSK-IMPACT targeted sequencing, prior therapies, conditioning regimen, fibrosis grade (0–3), donor chimerism, and outcome (remission or relapse) at last follow-up. Non-JAK2 driver patients (CALR/MPL; n=4) were excluded from JAK2 genotype-dependent analyses but retained for cell-type and niche analyses.

### Sample Processing

Bone marrow core biopsies from patients meeting WHO 2022 criteria^55^ for primary myelofibrosis were fixed in 10% buffered formalin overnight. After rinsing with cold water, cores were processed through an automated EDTA decalcification protocol (Milestone KOS instrument, 37-45°C; EDTA pH 7.2) for 7-10 hours to preserve nucleic acid integrity, followed by standard tissue processing into formalin fixed paraffin embedded (FFPE) blocks. Archival bone marrow core biopsies were retrieved from the archive of the Pathology Department of MSKCC.

### Genotype-Informed Spatial Transcriptomics

Spatial transcriptomics was performed using the Xenium In Situ platform (10x Genomics) with multimodal cell segmentation according to the manufacturers recommended protocols. Each sample was profiled with a 480-gene panel comprising 380 genes from the Xenium Human Immuno-Oncology pre-designed panel plus 100 custom genes for hematopoietic lineage markers, immune subsets, and cytokines. Custom probes were also designed to detect: (1) wild-type and mutant-specific JAK2 V617F (G>T), (2) HLA allele-specific transcripts; and (3) sex chromosome–specific transcripts (XIST, RPS4Y1, DDX3Y, ZFY) for chimerism analysis. Mutation-specific probes hybridized only to the mutant base, enabling rolling-circle amplification exclusively from mutant transcripts. FFPE sections (5 µm) were deparaffinized and processed according to manufacturer protocols and imaged on Xenium Analyzers. Post-Xenium H&E staining and adjacent trichrome and reticulin sections were obtained for all samples.

### Post Xenium H&E

Following a Xenium Analyzer (10x Genomics) imaging run, Xenium slides were immersed in Quencher removal solution, followed by a modified H&E staining protocol (protocol available on 10x Genomics website). Subsequently, H&E stained Xenium slides were scanned via a Pannoramic scanner (3DHistech, Budapest, Hungary) using a 20x/0.8NA objective. A hematoxylin channel was color deconvolved from the whole slide image of H&E-stained tissue. This channel was aligned to the DAPI channel from Xenium via linear registration (imregcorr function in MATLAB’s Image Processing Toolbox) followed by nonlinear registration (imregdemons function in MATLAB’s Image Processing Toolbox). The resulting calculated transformation was applied to the whole slide image of H&E-stained tissue, yielding an H&E image in the same coordinate space as the Xenium image.

### Xenium Pre-processing and Re-segmentation

Base calling, transcript decoding and the initial multimodal cell segmentation were done by the onboard Xenium analysis software. Sections were re-segmented with Proseg 3.0.7^56^, initialized from the onboard segmentation, with transcript assignment limited to 100 µm from a nucleus; Proseg cells were used for all downstream analysis. Each assigned transcript was matched to its onboard quality value (QV). Gene-expression and negative-control transcripts with QV < 15 were removed; at this threshold negative-control codewords made up ≤ 0.3% of retained calls in every section. Mutation-probe transcripts and sex-chromosome genes were kept at any QV, since they are rare and called by presence. Proseg leaves a fraction of the rare mutation-probe transcripts unassigned; these were assigned to the cell polygon containing them. Cells with fewer than 10 gene-expression transcripts were removed, leaving 4,669,857 cells across 70 sections.

### Xenium Cell Typing

Gene-expression counts were normalized by library size, rescaled to a total of 50 per cell and transformed as ln(1 + x). Embedding and clustering used 465 features, leaving out mutation-allele and wild-type locus probes. Across the cohort, these 465 features were reduced to 200 principal components (82.8% of the total variance) and integrated across sections with Harmony (harmonypy 0.2.0^57^), with section as the batch key. Cells were clustered with Leiden (resolution 1.0) on a 15-nearest-neighbor graph based on cosine distance in the PCA embedding and visualized by UMAP. On review of this first clustering, small clusters that were restricted to individual sections and carried no lineage marker profile (1,094 cells, 0.02% of the total) were removed as technical artifacts, and the graph and UMAP were recomputed. Cells were typed manually from the Leiden clusters and their differentially expressed genes, in consultation with a hematopathologist, into 29 cell types; myeloid progenitor and T/NK cells were subclustered to resolve granulocyte progenitors and T and NK cell states. T/NK clusters with at least two of their top five marker genes from another lineage were labeled T/NK mixed and not subtyped. Clusters with low per-cell transcript counts whose markers showed no coherent lineage signal were labeled Indeterminate. Indeterminate cells had a median of 18 gene-expression transcripts (interquartile range 13–30) against 54 (26–110) for resolved cells. Indeterminate (635,222 cells) and T/NK mixed (33,270) cells were kept in the data set and in spatial neighborhoods, but left out of composition, differential expression and proximity statistics.

### Donor/Host Chimerism

In sex-mismatched transplants, cells with XIST transcripts were assigned to the female and cells with DDX3Y, RPS4Y1 or ZFY transcripts to the male partner (host or donor depending on the pairing). Cells with both signals, or neither, were left unassigned. Cells carrying a transcript of the patient’s driver-mutation probe were also called host.

### JAK2 Mutant Cell Calling and Differential Gene Expression Analysis

Cells were called JAK2-mutant if they carried at least one transcript of the JAK2 V617F mutant-allele probe (JAK2_ALT_1848:T). Section-level JAK2 VAF was the mutant probe count divided by the sum of mutant and wild-type probe counts at the same locus and was compared with clinical MSK-IMPACT VAFs. Mutant vs wild-type expression was compared by pseudobulk DESeq2 (pydeseq2): counts summed per section and condition, clone-zone cells (probe-positive and imputed; see Clone-Zone Imputation) against all other cells of the same section, design ∼ section + condition. For the program-level comparison (Fig. 5d,e) this was pooled over the myeloid, erythroid and megakaryocytic cells that clone zones can contain. For cell-type-resolved analyses it was repeated within each tier-3 cell type with at least 50 clone-zone cells. For Extended Data Fig. 7a, these cell types were analyzed together with cell type as an additional covariate. Pseudobulks had at least 10 cells, a cell type needed at least five pseudobulks per condition, and genes with at least five counts in at least 30% of pseudobulks were tested (Wald test). FDR was controlled with the Benjamini–Hochberg procedure within each comparison, and genes with FDR < 0.05 were considered significant.

### Clone-Zone Imputation

For each hematopoietic tier-2 cell type, the background JAK2 V617F probe rate was estimated as the fraction of probe-positive cells in sections from patients without the JAK2 mutation (pooled rate for types with fewer than 10,000 control cells). In JAK2-mutant sections, a myeloid, erythroid or megakaryocytic cell was assigned to the clone zone if all of these held among its 100 nearest neighbors: at least 15 neighbors (15%) were of its own type; at least one of those same-type neighbors was probe-positive; the probe-positive rate among same-type neighbors was at least 3 times that type’s background rate. Probe-positive cells were always included; lymphoid and unresolved cells were not imputed. Clone zones were defined on a fixed number of nearest neighbors rather than on the 50 µm radius used for niches so that every cell was tested on a neighborhood of the same size: the 15% same-type requirement is then always 15 cells, and the local probe-positive rate is estimated over a comparable number of cells, whereas a 50 µm neighborhood ranges from 35 to 97 cells (interquartile range) between sparse and dense marrow. The 100th neighbor lay at a median of 62 µm (interquartile range 51–90 µm), on the scale of the 50 µm niche neighborhoods. With 100 neighbors, a single probe-positive same-type neighbor corresponds to a local rate of at least 1%, more than five times the highest background rate of any eligible cell type. The requirement of 15 same-type neighbors ensures that the local rate is estimated from at least 15 cells. The neighborhood size was chosen by comparing 50, 100, 150 and 200 neighbors against sex-based host and donor calls in post-transplant sections, where host-derived non-lymphoid hematopoietic cells belong to the clone and donor-derived cells do not. Larger neighborhoods labeled more host cells and also more donor cells, and 100 was taken as the intermediate setting. With the final rule, 93% of imputed cells with a host or donor call were host-derived (**Extended Data Fig. 6c**) and 0.26% of cells in remission sections were labeled.

### Niche Analysis

A 50-µm radius graph was built within each section with Squidpy.^58^ A fixed radius keeps the physical scale of a neighborhood constant across sections that differ in cellularity, and it avoids the long edges that nearest-neighbor graphs draw across acellular marrow. A 50 µm radius has been used to define cellular neighborhoods in other single-cell spatial studies^59–61^ and lies within the range over which cells interact directly or through secreted factors.^62–64^ At this radius cells had a median of 67 neighbors (interquartile range 35–97), and 94.3% had at least 10. The mean neighbor count rose exponentially with radius, and thus 50um represented a balance between biological plausibility and computational burden (**Extended Data Fig. 5a**). For each cell, the composition of its neighbors over the 31 tier-3 labels (including Indeterminate and T/NK mixed) was centered-log-ratio (CLR) transformed (pseudocount 1e-5). MiniBatchKMeans (k = 20) was fit on the 4.4 million cells with at least 10 neighbors; the remaining cells were assigned by a 15-nearest-neighbor vote in CLR space. The 20 niche centroids were grouped into 8 niche groups by Ward linkage. K-means was run at a finer resolution than the reported unit, and niches with similar composition were merged until the remaining groups had distinct cell-type compositions, which gave eight niche groups (**Extended Data Fig. 5e**). The Ward distance rose gradually across the merges from 20 to seven groups (7.8 to 12.7) and then stepped to 15.2. Cuts at seven and eight groups differ only in whether Granulopoietic and Erythro-myeloid progenitor niches are separate. Niche-group composition was compared across disease groups with a Dirichlet-multinomial model (brms), with niche-group cell counts per section ∼ disease group + (1 | patient), with pre-transplant as reference. Differences in expected proportion are reported with 95% credible intervals. Mutant enrichment per niche group was measured in disease-active sections of JAK2-mutant patients as the number of probe-positive megakaryocytic, erythroid and myeloid cells in the group against the number expected from the section’s overall rate. The log rate ratio was estimated per group with a Poisson generalized estimating equation (log expected count as offset; sections clustered by patient), and P values were Benjamini-Hochberg (BH)-corrected across groups.

### Immune Proximity Analysis

Distances were computed within each section from each JAK2 probe-positive cell to the nearest cell of each T and NK subset. For the NK comparison, we used the fraction of mutant cells with a CD56bright vs CD56dim NK cell within 50 µm; relapse and pre-transplant sections were compared by OLS with patient-clustered standard errors. For gene-level analyses, T and NK cells within 50 µm of a mutant cell were compared with T and NK cells more than 150 µm away. The proximal zone uses the 50 µm radius that defines neighborhoods. The distal zone starts at 150 µm, where the distance profile of the effector score had returned to about 0.1 log₂ units below its level at 200–500 µm (**Fig. 5g**). Cells between 50 and 150 µm were left out to separate the two groups. The enrichment score (**Fig. 5h**) uses no distance threshold and gave the same result. Counts were summed per section and zone and tested with DESeq2 (∼ section + zone), as above. Distance profiles for a composite effector score (mean of GZMB, GNLY and PRF1) were computed per section and compared between 0–50 µm and 200–500 µm with a Wilcoxon signed-rank test across sections. Enrichment of individual genes near mutant cells was also scored with a distance-ranked running-sum statistic per section: cells that were neither probe-positive nor in a clone zone were ranked by distance to the nearest probe-positive cell, a normalized running sum of each gene’s expression was computed along the ranking, and its signed peak (the enrichment score) was tested across sections with a Wilcoxon signed-rank test and BH correction.

### Checkpoint Burden

For clone-zone myeloid cells (including megakaryocytes) in untreated, pre-transplant and relapse sections, and non-clone myeloid cells in remission sections, a cell was counted positive for each of 14 checkpoint genes with at least one transcript. Burden (genes per cell) was averaged per section and compared across groups with Kruskal-Wallis.

#### Generation of CAR-T constructs

CAR Constructs were cloned into the SFG gammaretroviral vector with human signaling domains. Retroviral producer cell lines were generated by using CaPO_4_ (Promega) according to the manufacturer’s instructions to transiently transfect gpg29 fibroblasts (H29) with retroviral constructs encoding the TCR. The supernatant from the H29 cells was used to transduce 293Glv9 to produce stable retroviral producer cell lines.

#### T-cell Isolation and Retroviral Transduction

Briefly, PB mononuclear cells were isolated from healthy donor PB or leukopacks (New York Blood Center). Following red blood cell lysis with ACK (ammonium–chloride–potassium) Lysing Buffer (Lonza), human T cells were isolated from PB mononuclear cells (StemCell Technologies) and subsequently activated with 100 IU/mL of IL-2 and Dynabeads Human T-Activator CD3/CD28 at a bead cell ratio of 1:5 (Thermo Fisher Scientific). Forty-eight hours after the initial expansion, T cells were spinoculated with viral supernatant collected from 293Glv9 packaging cells on RetroNectin-coated plates on two consecutive days (Takara Clontech). All experiments were normalized for viable cells with a mCherry control construct. Cells were assessed for transduction efficiency by staining with the mCherry tag or APC anti-FLAG (BioLegend) on day 5 after transduction and used for co-culture experiments.

### Tumor–TCR–T Cell Co-culture

Marimo cells were a gift from the laboratory of Dr. Stephen Oh and were validated to contain the CALR mutation through targeted NGS. The cytolytic capacity of TCR-modified human T cells was assessed through a luciferase-killing assay. TCR T cells were co-cultured with 1 × 104 target cells (SET2 cells: HLA-A*0201/HA-1H+/-) at various E:T ratios in quadruplicate in white-walled 96-well plates (Thermo Fisher Scientific) in a total volume of 200 µL of cell media. Target cells were plated with nonsignaling control T cells (mCherry) at the same cell densities to determine maximal luciferase expression as a reference (max signal). Twenty-four hours or 72 hours later, 15 µg D-luciferin (Gold Biotechnology) dissolved in 50 µL PBS was added to each well. The emitted luminescence of each sample (sample signal) was detected in a Spark plate reader (Tecan) and measured using SparkControl software (Tecan). Percent lysis was determined as 100 − [(sample signal/average max signal) ×100].

#### Cytotoxicity assays

The cytolytic capacity of CAR-modified human T cells was assessed through a luciferase-killing assay with or without the addition of rTGF-β1 at 10 ng/mL. CAR-T cells were co-cultured with 2 × 10^4^ target cells (MARIMO, containing an endogenous CALR mutation) at various E:T ratios in quadruplicate in white-walled 96-well plates (Thermo Fisher Scientific) in a total volume of 200 µL of cell medium. Target cells were plated with nonsignaling control T cells (mCherry) at the same cell densities to determine maximal luciferase expression as a reference (max signal). Twenty-four or 72 hours later, 15 µg of D-luciferin (Gold Biotechnology) dissolved in 50 µL of PBS was added to each well. The emitted luminescence of each sample (sample signal) was detected using a Spark plate reader (Tecan) and measured using SparkControl software (Tecan). Percent lysis was determined as 100 − [(sample signal/average max signal) × 100].

#### Proliferation assay

CAR-T cells were co-cultured with MARIMO cells at an 8:1 CAR-T:tumor cell ratio in clear-bottom, black 96-well plates. T-cell proliferation (measured by mCherry count) and tumor-cell growth (measured by GFP count) were monitored over 5 days using the IncuCyte S3 Live-Cell Analysis Platform (Sartorius).

### Flow cytometry

CAR-T cells were co-cultured with MARIMO cells in the presence or absence of rTGF-β1 in white-walled 96-well plates (Thermo Fisher Scientific) for 24 hours. Following co-culture, cells were harvested and stained with PE-Cy7-conjugated anti-human CD69 (clone FN50; BioLegend, Cat# 310911; RRID: AB_314846; 1:200) and APC-conjugated anti-human CD3 (clone OKT3; BioLegend, Cat# 317341; RRID: AB_2563409; 1:200). Samples were acquired using a BD LSRFortessa flow cytometer (BD Biosciences), and data were analyzed using FlowJo software (version 10; RRID: SCR_008520).

## Data Availability

The Xenium data will be available publicly available at the time of publication. Any additional information required to reanalyze the data reported in this paper is available from the lead contact upon request.

## Code availability

Custom code for this study will be available at time of publication. Segmentation used Proseg 3.0.7; all other analyses used published packages, and their versions are listed in the repository.

## ACKNOWLEDGEMENTS

J.B. was supported by Blood Cancer United, the Lauri Strauss Leukemia Research Foundation and the MPN Research Foundation Breakthrough Challenge award. S.T. is supported by a Blood Cancer United Career Development Award. P.Z. is supported by the Damon Runyon Cancer Foundation and NIH/NCI 1K99CA314714. N.M. was supported by the François Wallace Monahan Fellowship. S.D.W. is supported by an ASH Scholar Junior Faculty Award, NIH/NHLBI R01HL181969, MSK Comedy vs Cancer, NIH/NCI 1K08CA29327, and a DKMS John Hansen Research Grant. J.M.C. is supported by NIH/National Cancer Institute (NCI) (K08 CA259161, R01 CA312002). R.K.R is supported by P01CA108671 (NCI). O.A.-W. was supported by the Edward P. Evans Foundation, NIH/National Cancer Institute (NCI) (R01 CA251138, R01 CA283364, R35CA304457, R01 CA242020 and P50 CA254838-01), and NIH/NHLBI (R01 HL128239), Neil S. Hirsch Foundation, Blood Cancer United, and the Mike & Sofia Segal Foundation. We acknowledge the use of the High-Performance Computing Cluster, Flow Cytometry Core Facility Integrated Genomics Operation Core (RRID: SCR_027801), funded by the NCI Cancer Center Support Grant to MSKCC (CCSG, P30 CA008748). The authors would also like to acknowledge the Sawris foundation and the Annette and Anthony Albanese Foundation for supporting this work.

## AUTHOR CONTRIBUTIONS

J.B., R.S., R.C., R.R., and O.A-W. developed the study concept. J.B., S.T., J.C., and R.S. performed Xenium panel design, clone-zone imputation, and niche analysis. S.T. and J.C. performed formal Xenium analysis. Sample acquisition and histopathology were performed by J.B., B.K., E.R., K.A., A.B., A.D.G., B.C., S.G., C.H., S.D., and R.T. CAR-T design was performed by J.B., P.Z., A.C., O.E., and A.F.D. Functional assays were designed and performed by J.B., P.Z., A.Y., R.S., A.V.H.S., A.M.L., and L.M.N. B.Z., Y.H, assisted with data visualization. N.M., C.S., R.C., N.F. generated spatial transcriptomic data. J.C., R.R., and O.A-W. supervised the study. Funding for the work was provided by R.T., J.C., R.R., and O.A-W. The manuscript was written by J.B., S.T., O.A.W. All authors participated in reviewing and editing of the manuscript.

---

**Extended Data Fig. 1.**
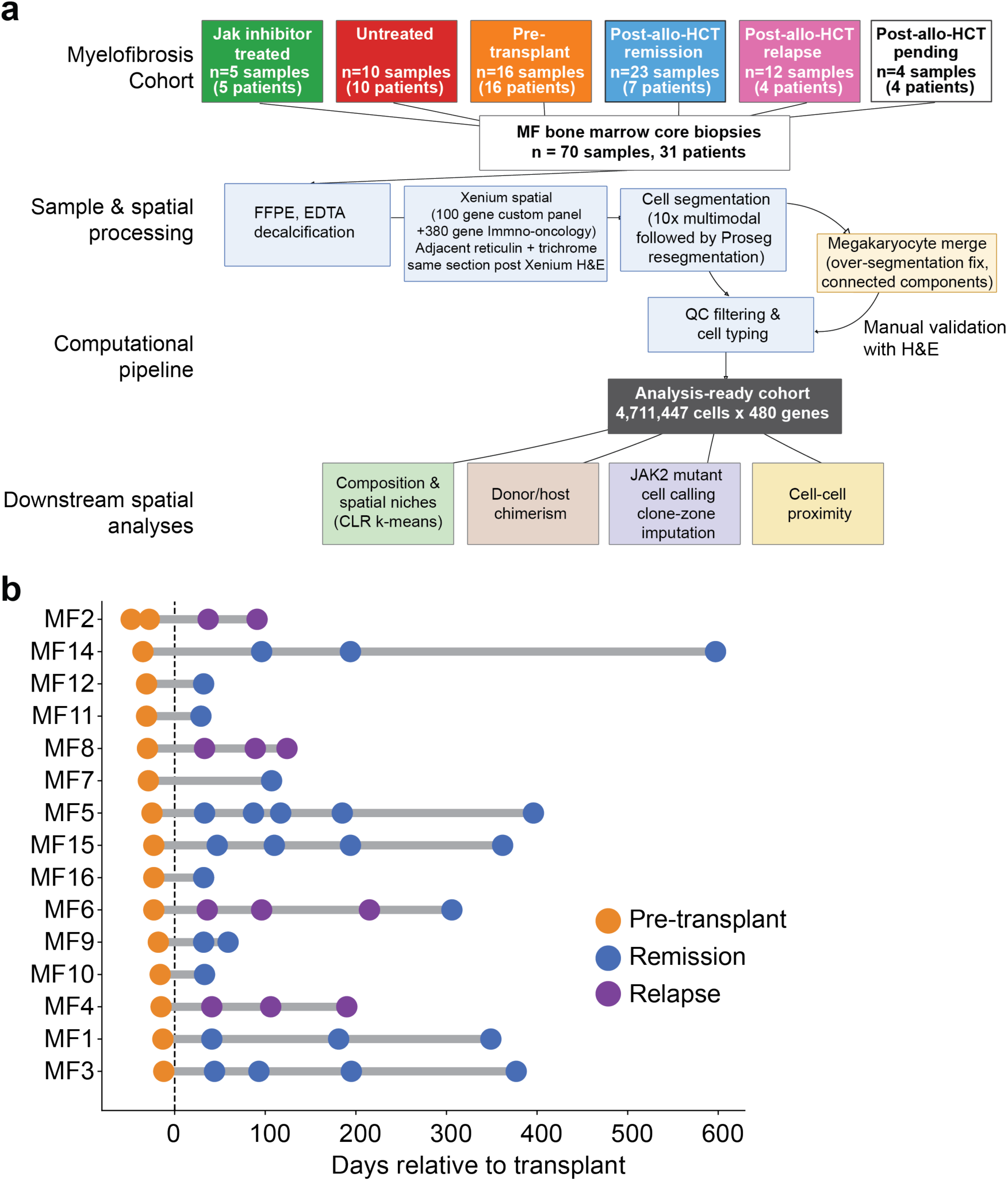
Study workflow and time points of longitudinal bone marrow biopsies from patients with myelofibrosis pre- and post-transplant. **(a)** Overall study design and computational workflow. First row, composition of the cohort of patients with MF by clinical group. Bone marrow core biopsies were clinically obtained following FFPE fixation and EDTA decalcification. Second row, Xenium spatial profiling was then performed using a 100-gene custom panel + 380-gene Immuno-Oncology panel with adjacent trichrome/reticulin and same-section post-Xenium hematoxylin and eosin staining. Third row, the computational pipeline consisted of 10x multimodal segmentation followed by Proseg re-segmentation, megakaryocyte over-segmentation merge via connected components, and three-tier QC/cell-typing with manual H&E validation. Bottom row, downstream spatial analyses included evaluation of composition/spatial niches via CLR + k-means, donor/host chimerism analysis, JAK2 V617F mutation detection and clone-zone imputation, as well as cell–cell proximity analyses. **(b)** Timeline of longitudinal bone marrow biopsies for MF patients undergoing allogeneic hematopoietic cell transplant relative to day 0 of transplant. Each row represents a patient; colored points indicate pre-transplant (orange), remission (blue), and relapse (purple) bone marrow biopsies used for analysis.

**Extended Data Fig. 2.**
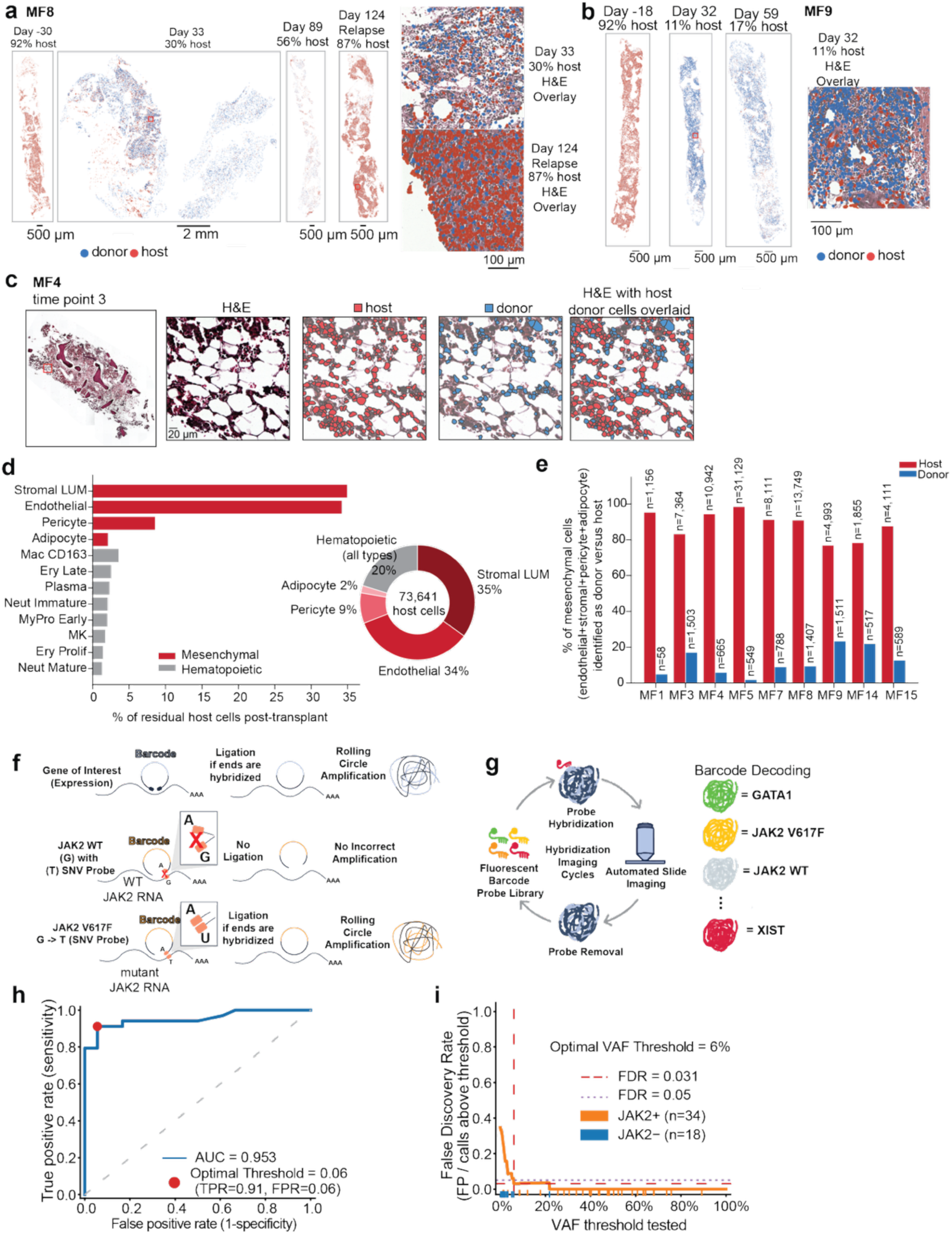
Use of Xenium spatial transcriptomics to distinguish host and donor cells as well as genotype the JAK2 V617F mutation in tissue. **(a)** Spatial evaluation of donor-host chimerism in a representative relapsing patient (MF8) who underwent allogeneic transplant with a sex-mismatched donor. **(b)** As in (a) for a representative patient who remains in remission (MF9). **(c)** As in (a) but overlaid on tissue in a representative post-transplant relapse section (timepoint three sample from patient MF4). Left to right, hematoxylin and eosin (H&E) stain of whole bone marrow section. Zoomed in section shows H&E, cell-segmentation overlay showing RNA-based chimerism calls. Chimerism-call composition overlaid with H&E, initially showing host alone, then showing donor alone and finally both host and donor on the region of interest. **(d)** Percentage (%) of residual host bone marrow cells at post-transplantation time points. Red color indicates mesenchymal cell types, grey color hematopoietic cell types. Abbreviations: Ery late: late erythroblast; Ery Prolif: proliferating erythroblast; Mac CD163: CD163+ macrophage; MK: megakaryocytes; MyPro early: early myeloid progenitor; Neut Immature: Immature neutrophils; Neut Mature: mature neutrophils. Stromal LUM, CXCL12⁺ lumican⁺ (LUM) stromal cell. **(e)** % of cells mesenchymal cells identified as host versus donor post-transplant for each patient indicated. Absolute cell numbers are also indicated above each bar. **(f)** Schematic of the single-nucleotide-variant (SNV) specific padlock probe design used for JAK2 V617F detection. Ligation and rolling-circle amplification occur only when probe ends perfectly hybridize across the targeted base (G>T), preventing signal from wild-type alleles and ensuring single-molecule specificity. **(g)** Overview of the in situ barcoded transcriptomics workflow. Cycles of probe hybridization, fluorescent imaging, and probe removal generate a barcode image stack that is decoded to gene identities, including JAK2 V617F, JAK2 wild-type, GATA1, and XIST. **(h)** Performance of the Xenium probe to detect the transcript encoding the JAK2 V617F mutation. Receiver operating characteristic (ROC) curve comparing probe sensitivity and specificity across samples with known JAK2 status (AUC=0.953). The optimal variant-calling threshold (T=0.06, red dot) balances true-positive and false-positive rates (TPR and FPR respectively). **(i)** False discovery rate (FDR) as a function of variant allele frequency (VAF) threshold for JAK2 mutant (n=34) and JAK2 wild-type (n=18) samples; the chosen threshold (T=0.06) corresponds to an FDR≈0.03.

**Extended Data Fig. 3.**
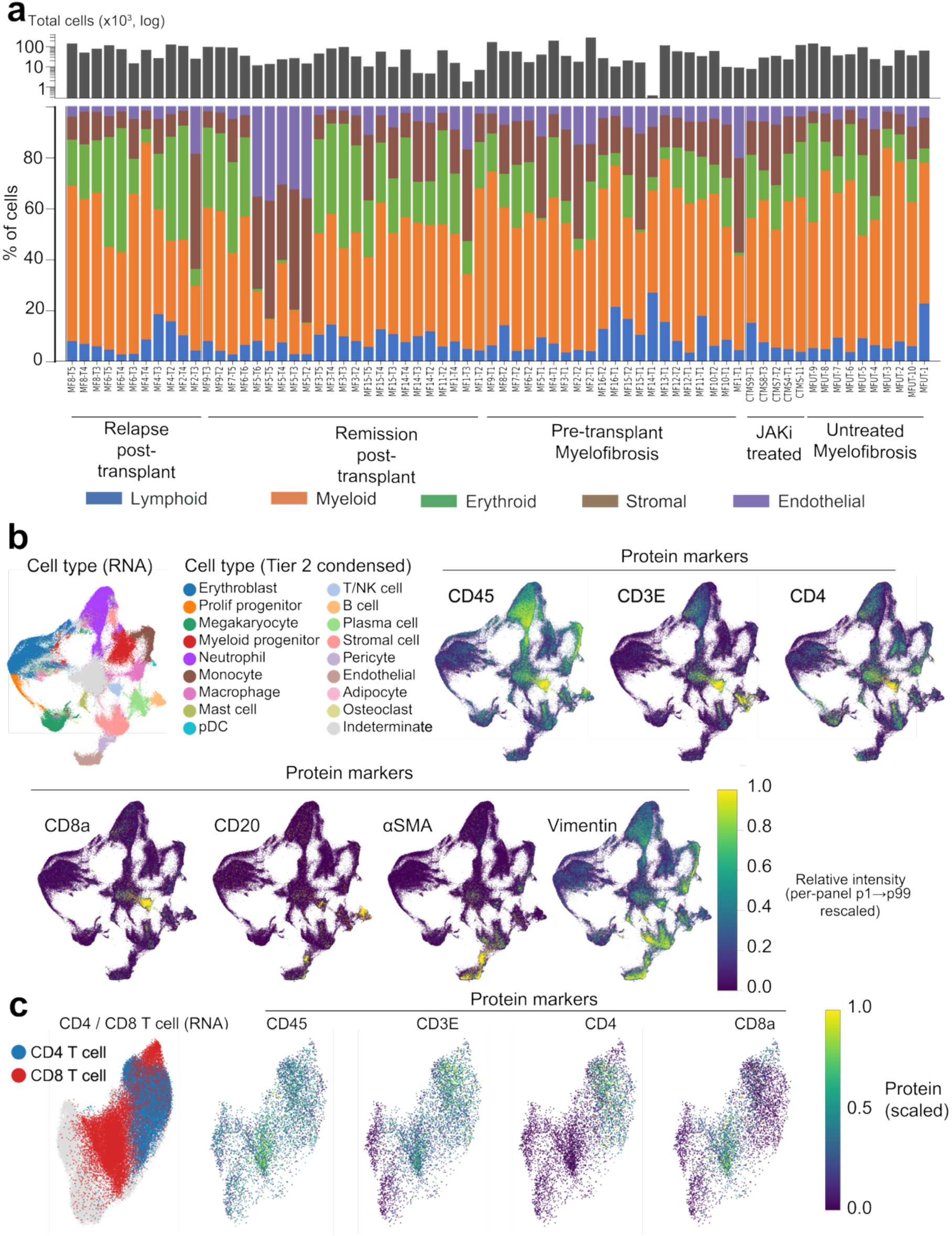
Spatial cell typing and cell typing validation of bone marrow biopsies from patients with myelofibrosis. **(a)** Total cell numbers and lineage fractions per sample (lymphoid, myeloid, erythroid, stromal, endothelial) grouped by disease state. **(b)** UMAP of cell populations defined by RNAs expressed alongside protein-intensity UMAPs for CD45, CD3E, CD4, CD56, CD20, αSMA, and Vimentin, showing the distribution of each protein marker across the whole dataset (pan-immune, T-cell, NK, B-cell, and stromal/smooth-muscle compartments) against independent protein staining. **(c)** As in (b) but for CD4 and CD8 T cells.

**Extended Data Fig. 4.**
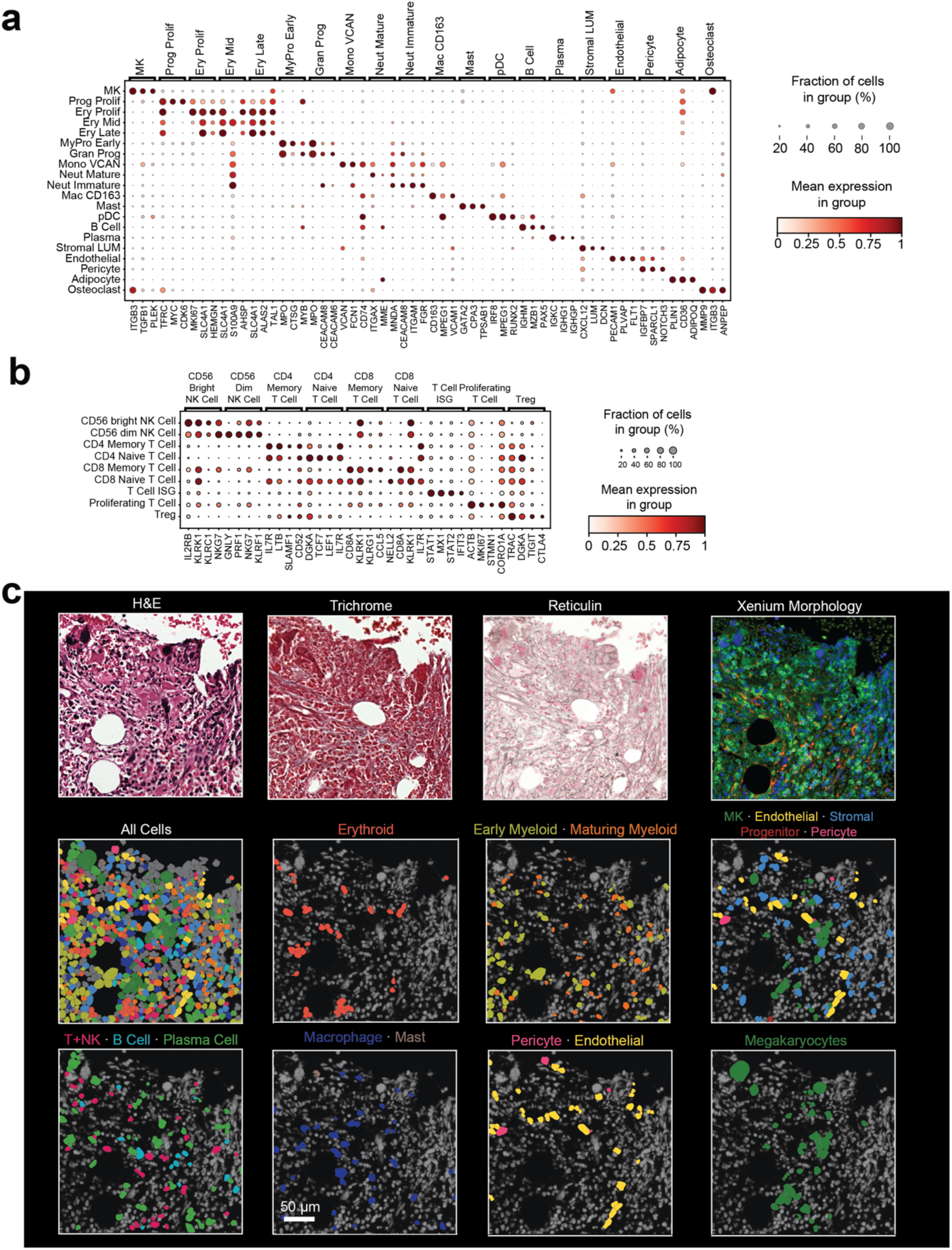
Spatial cell typing of bone marrow biopsies in patients with myelofibrosis. **(a)** Extended dot plot of mRNA expression of discriminative marker genes across all the 20 cell types outside of T/NK cells from the bone marrow Xenium data. Dot size = fraction of cells expressing; color = mean expression. **(b)** Dot plot of mRNA expression of marker genes within T/NK subclusters from the bone marrow Xenium data. Dot size = fraction of cells expressing; color = mean expression. **(c)** Representative spatial overlays of selected types on H&E-registered Xenium sections, highlighting accurate capture of adherent and matrix-associated lineages including megakaryocytes, endothelial cells, stromal cells, pericytes, adipocytes, mast cells, and osteoclasts.

**Extended Data Fig. 5.**
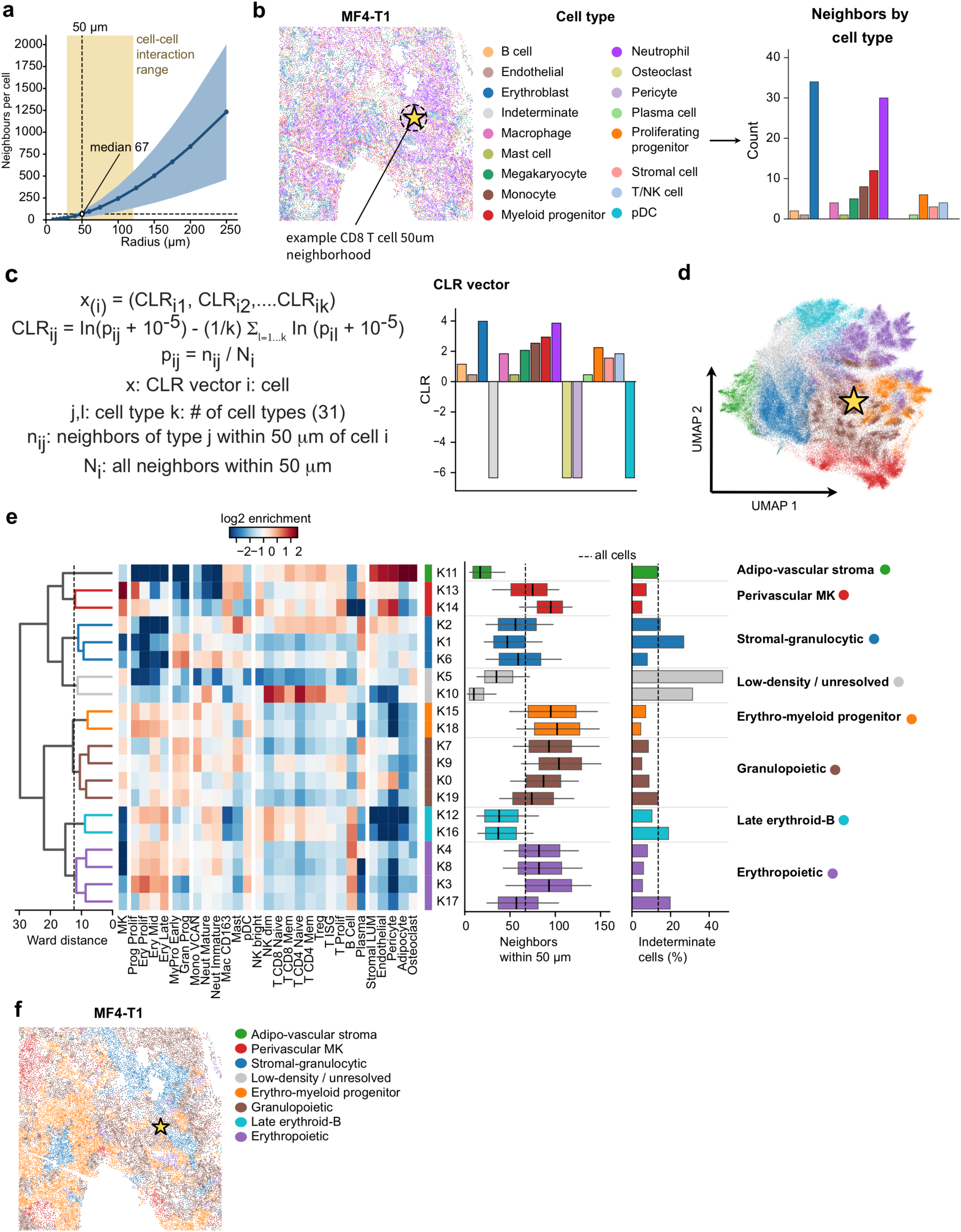
Definition of spatial niches. **(a)** Neighbor count as a function of neighborhood radius. The line is the mean number of other cells within the radius, over all 4,669,857 cells, and the band is one standard deviation. Dashed lines mark the 50 µm radius used for the niche analysis and the median neighbor count at that radius (median = 67; interquartile range 35–97). The shaded band (30–120 µm; cell-cell interaction range) spans measured published length scales of short-range communication by secreted cytokines. The mean count is 68 at 50 µm, 243 at 100 µm, and 1,232 at 250 µm. **(b)** Left, Representative image of cell types in a pre-transplant section of patient MF4 (MF4-T1), colored by cell type; the star marks an example CD8 T cell and the dashed circle its 50 µm neighborhood. Right, the number of neighboring cells of each type. **(c)** For each cell, the proportion of its neighbors of each cell type is centered log-ratio (CLR) transformed, summing over all K = 31 cell-type labels (resolved types, including Indeterminate and T/NK mixed annotations). Each cell is thus described by a 31-dimensional composition vector; right, the vector of the example cell. **(d)** UMAP of 200,000 randomly sampled cells with at least 10 neighbors, colored by niche group (k-means niches, k = 20, joined into eight groups; Methods); the star marks the example cell, which falls in the Granulopoietic group. **(e)** Heatmap showing grouping of the 20 niches into eight niche groups. Left, Ward linkage of the 20 niche centroids (mean CLR neighborhood composition of the fitted cells); branches are colored by niche group and the dashed line marks the cut that gives eight groups. Center, log₂ enrichment of each cell type in each niche relative to the cohort, with niches (K0–K19) in the order of the tree. Right, the number of other cells within 50 µm of each cell, for the cells of each niche (box, interquartile range; line, median; whiskers, 10th to 90th percentile), and the percentage of the cells of each niche that are Indeterminate (no resolved cell type); dashed lines, the values over all cells (median 67 neighbors; 13.6% Indeterminate). The Low-density / unresolved group (K5 and K10) had a median of 19 neighbors and 38% Indeterminate cells, the highest share of any group; resolved T and NK cells, although enriched in K10, made up 3.1% of its cells. Adipo-vascular stroma (K11) was similarly sparse (median 17 neighbors) but had 13% Indeterminate cells. **(f)** Representative image of niche groups mapped back onto the section in (b); star, the example cell.

**Extended Data Fig. 6.**
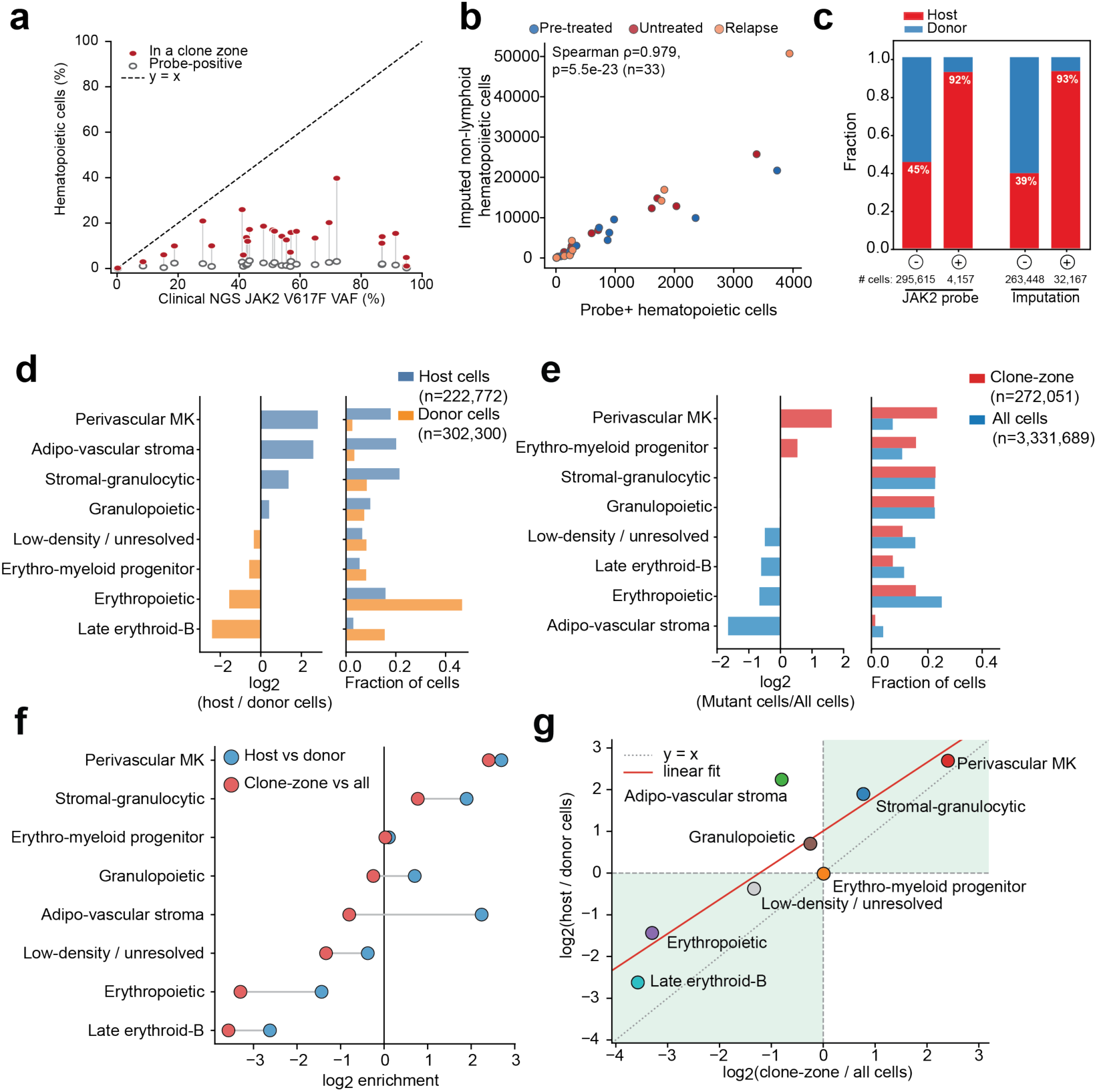
Host-derived and JAK2 V617F-mutant cells are enriched in the same niche groups and clone-zone imputation preserves host specificity. **(a)** Mutant-cell fractions measured in tissue against the clinical JAK2 V617F VAF. For each section, the fraction of hematopoietic cells with at least one JAK2 V617F probe transcript (open circles) and the fraction assigned to a clone zone (filled circles) are joined by a grey line and plotted against the clinical NGS VAF of the same timepoint (27 sections from untreated, pre-transplant and relapse marrows of JAK2 V617F-mutant patients with a detectable clinical VAF. Dashed line, y = x; points below it are cell fractions lower than the clinical VAF. Probe-positive cells were a median 1.7% of hematopoietic cells and at most 3.4%, including sections with a VAF above 85%. Clone-zone cells were a median 14% of hematopoietic cells, a median 0.29 of the clinical VAF, and below the VAF in all 27 sections. **(b)** Relationship between the number of probe-positive hematopoietic cells and the number of imputed clone-zone non-lymphoid hematopoietic cells across disease-active samples. Each point represents a sample colored by disease state; Spearman correlation across sections. **(c)** Host versus donor composition for JAK2 probe-based and imputed clone labels in post-transplant JAK2-mutant samples (8 remission, 6 relapse). **(d)** Host versus donor cells in post-transplant sections. Left, log_2_ ratio of the fraction of host cells (blue) to the fraction of donor cells (orange) in each niche group; right, the fraction of host cells (n = 222,772) and of donor cells (n = 302,300) in each group. Host and donor calls are made per cell from host- and donor-sex transcripts in sex-mismatched transplants and JAK2 V617F mutant probe detection. **(e)** Mutant clone-zone cells versus all cells in the 47 sections from JAK2 V617F-mutant patients. Left, log2 ratio of the fraction of clone-zone cells (red, n = 272,051) to the fraction of all cells (blue, n = 3,331,689) in each niche group; right, the two fractions. In (d) and (e), groups are ordered by the log_2_ ratio shown. **(f)** Both enrichments per niche group, recomputed over the same cells: the 15 post-transplant sections from 6 JAK2 V617F-mutant patients with at least 100 host and 100 donor cells (MF1, MF3, MF4, MF7, MF8, MF12). Blue, log_2_(host/donor); red, log_2_(clone-zone/all cells). Groups are ordered by clone-zone enrichment. **(g)** The values in (f) plotted against each other (Pearson r = 0.88, P = 0.004; Spearman ρ = 0.83, P = 0.01; n = 8 niche groups). Red line, least-squares fit; dotted line, y = x; shaded quadrants, groups enriched or depleted on both axes.

**Extended Data Fig. 7.**
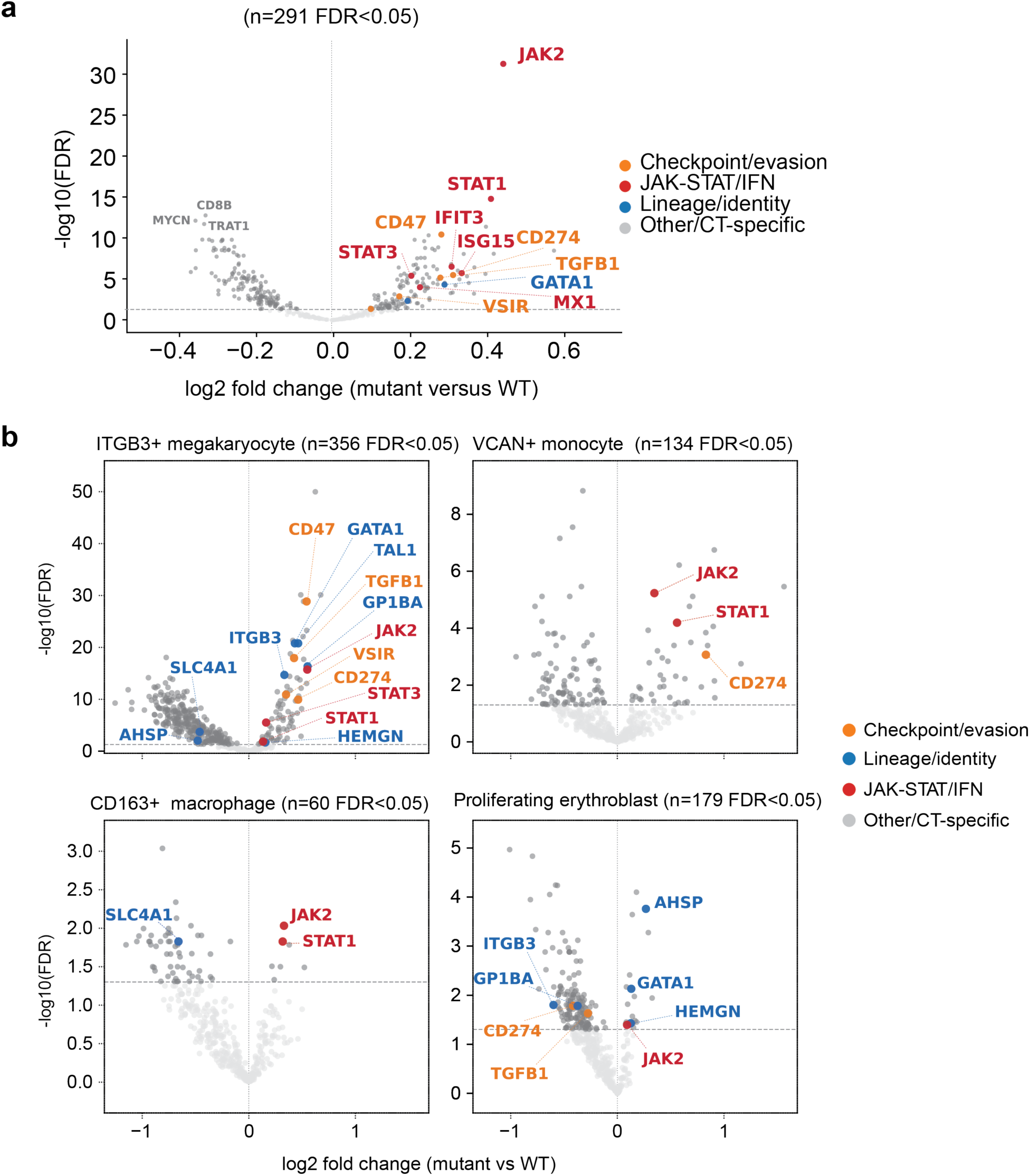
JAK2 mutant clone-zone imputation preserves host specificity and reveals lineage-resolved programs in JAK2-mutant cells. **(a)** Volcano plot of differentially expressed genes in clone-zone versus other cells of the same type within the same section, pooled over cell types (pseudobulk DESeq2 with section and cell type as covariates; Methods); n = 291 genes with FDR < 0.05. Volcano plot colored by gene program (checkpoint/evasion, JAK-STAT/IFN, lineage/identity, other/cell-type-specific); JAK2, STAT1, CD274, CD47, IFIT3, ISG15, MX1, HAVCR2, and STAT3 are labeled. **(b)** As in (a), within each cell type (Fig. 5f), for megakaryocytes, VCAN⁺ monocytes, CD163⁺ macrophages and proliferating erythroblasts.

**Extended Data Fig. 8.**
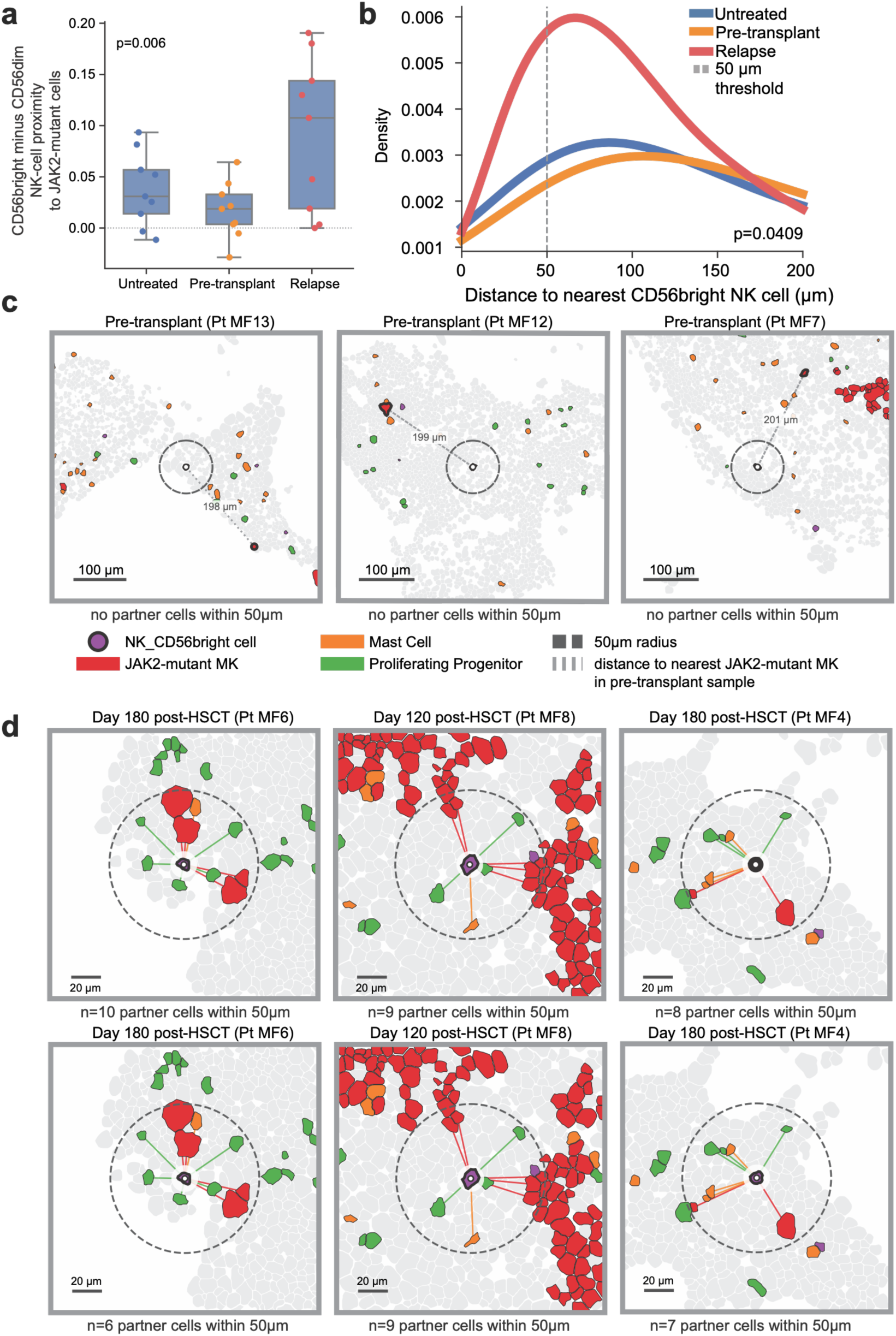
CD56bright NK cells are proximal to JAK2 mutant cells at relapse post allogeneic hematopoietic stem cell transplant. **(a)** Boxplot of CD56^bright^ minus CD56^dim^ proximity to JAK2 mutant cells, (fraction within 50 μm). One value per sample, stratified by disease state (untreated, pre-transplant, and relapse where values above zero indicate preferential recruitment of CD56^bright^ over CD56^dim^ NK cells. Relapse versus pre-transplant, +7.4 percentage points, p=0.006 (ordinary least squares linear model with patient-clustered standard errors). **(b)** Density of distance from each JAK2 mutant cell to its nearest CD56^bright^ NK cell, by MF disease state, with a 50 µm reference threshold. Sample Level Kruskal-Wallis p=0.041. **(c)** Three pre-transplant examples (MF13, MF12, MF7) highlighting CD56^bright^ NK cell at the center (purple) with no partner JAK2 mutant megakaryocyte, mast cell or proliferating progenitor within 50um. **(d)** Six post allo-HSCT examples of relapse (2 fields per JAK2 mutant relapse, MF4, MF6, MF8) where CD56^bright^ NK cell at the center (purple) is within 50um proximity to JAK2 mutant MK, mast cell or proliferating progenitor partner (colored lines).

**Extended Data Fig. 9.**
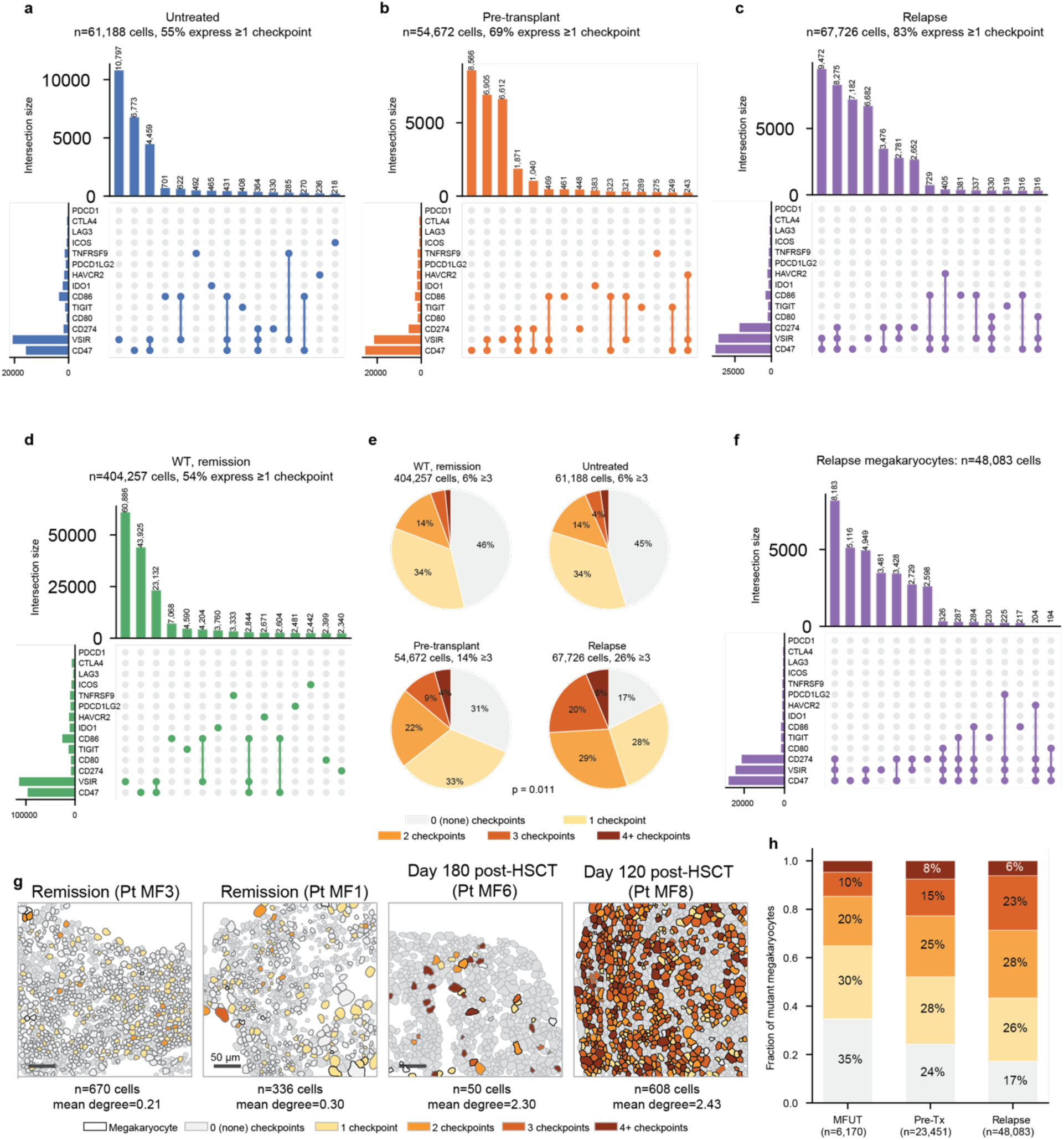
Checkpoint receptor co-expression and burden on JAK2-mutant myeloid cells and megakaryocytes increases with disease progression. (a-d) UpSet plots of the expression of mRNAs encoding 14 different immune checkpoints amongst bone marrow myeloid cells from (a) untreated patients with MF, (b) MF patients pre-transplant, (c) at relapse post-transplant (“Relapse”), and (d) at post-transplant remission (“WT, remission”). **(e)** Pie charts depicting distinct number of checkpoint genes co-expressed per cell (ranging from 0 to >4 co-expressed mRNAs). Kruskal-Wallis p=0.011 for the mean number of checkpoint genes per cell per section across untreated, pre-transplant and relapse (33 sections). **(f)** UpSet plots of the expression of mRNAs encoding 14 different immune checkpoints in JAK2 mutant megakaryocytes at relapse (n=48,083 cells). The largest group consists of megakaryocytes co-expressing CD47, VSIR, and CD274 (8,183 cells, 17% of total). **(g)** Four representative fields, representing disease states present in (e) where JAK2 mutant cells are colored by checkpoint burden and JAK2 mutant megakaryocytes are bold outlined. Scale bar 20um. **(h)** Bar plot showing the proportion of megakaryocytes expressing 0 to >4 immune checkpoints across disease stages.

**Extended Data Fig. 10.**
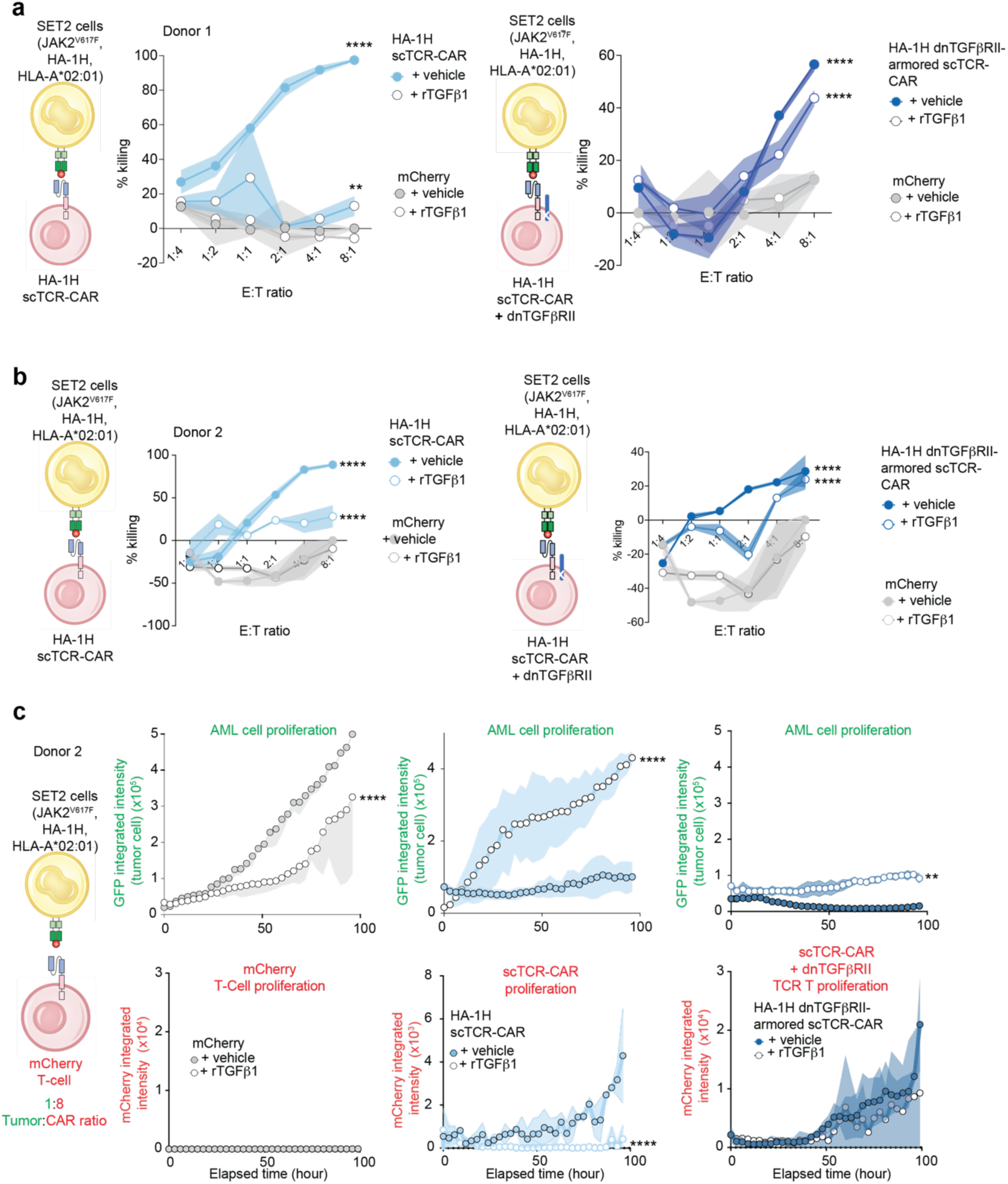
**Evaluation of dominant-negative TGF**β **receptor II (dnTGF**β**RII) armor for engineered minor histocompatibility antigen-specific T cells in the treatment of myelofibrosis. (a)** Percent (%) lysis of luciferase-labeled SET2 cells (a cell line with a naturally occurring *JAK2*^V617F^ mutation, and HLA-A*02:01/HA-1H genotype derived from a patient whose MPN transformed for AML) in co-culture with scTCR-CAR T cells (left) or scTCR-CAR T cells with dnTGFβRII armor (right) in the absence or presence of recombinant TGFβ1 (rTGFβ1;10 ng/ml) for 24 hours. A range of effector:tumor (E:T) ratios were tested as indicated on x-axis. mCherry transduced T cells are included as a negative control. Data are from technical duplicate using T cells from a single donor. **(b)** As in (a) but using T cells from a second independent T cell donor. **(c)** Growth of GFP-labeled SET2 cells (which are naturally HLA-A*02:01+ with the HA-1H genotype and contain an endogenous*JAK2* V617F mutation; top) in co-culture with mCherry-labeled T cells (bottom) in the absence or presence of rTGFβ1 (10ng/ml). T cell groups included mCherry control (left), scTCR-CAR against HA-1H (middle), or scTCR-CAR against HA-1H with dnTGFβRII armor (right). Cells were cultured at a ratio of 1:8 tumor:effector cells. Tumor GFP^+^ (top) and T cell (bottom) areas were measured using Incucyte live cell imaging. Mean±SD (indicated by shaded area) shown. Data are from technical duplicate using T cells from a single donor. Mean±SD shown. **p-value<0.01; ****p-value<0.0001. Two-way ANOVA with Dunnett’s multiple comparison test for statistical tests.

**Extended Data Fig. 11.**
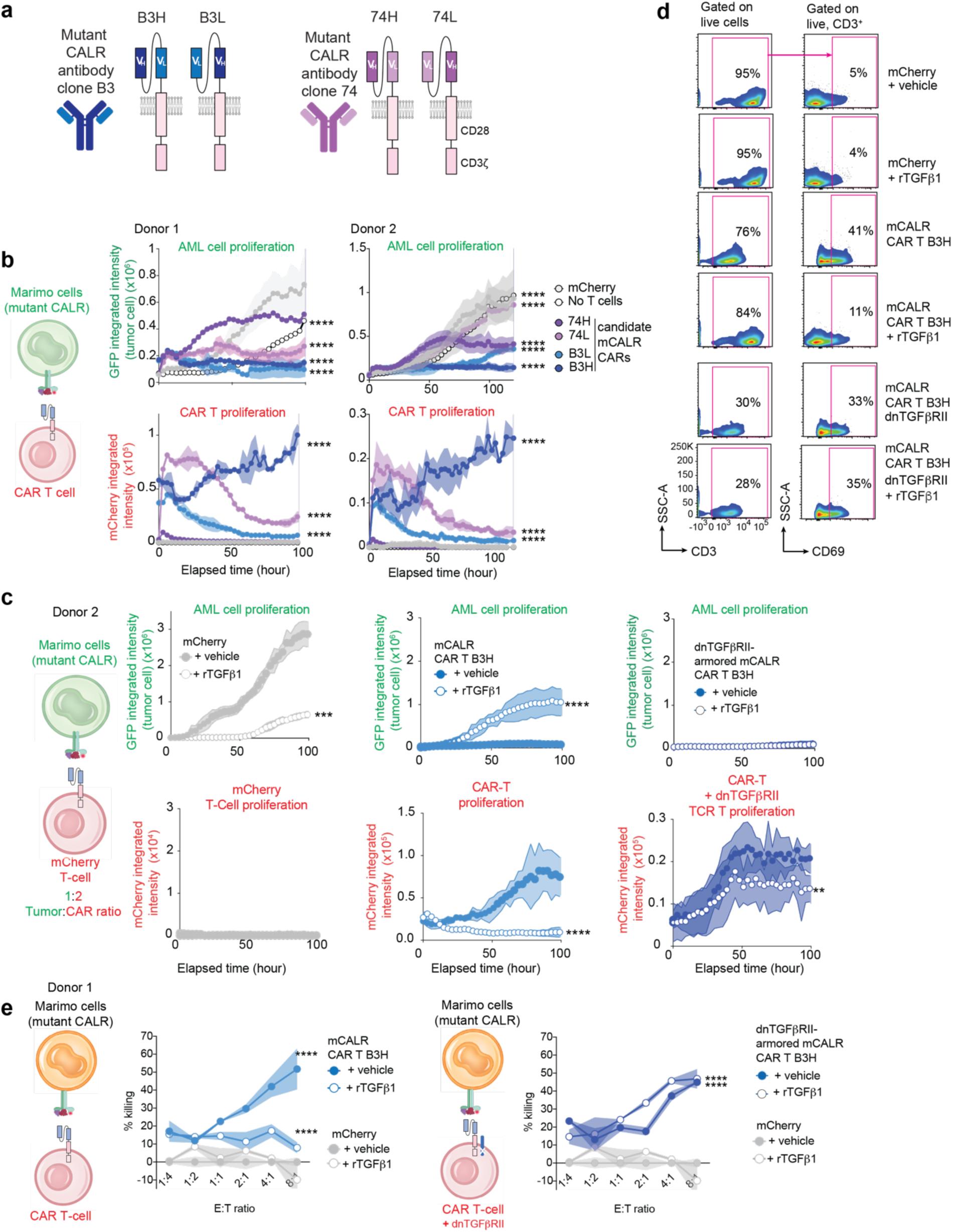
Evaluation of dominant-negative TGFβ receptor II (dnTGFβRII) armor in chimeric antigen receptor (CAR) T cells targeting mutant calreticulin (CALR). **(a)**Schema of two previously described anti-mutant CALR antibody clones, clone B3^50^ and clone 74.^51^ The Fab regions of these antibodies were converted into scFvs in heavy-light and light-heavy orientation to create four distinct anti-mCALR CAR T vectors. **(b)** GFP-labeled Marimo cells (which contain a naturally occurring *CALR* mutation) were co-cultured with mCherry-labeled T cells expressing the four T cell constructs targeting mCALR from (a). Cells were cultured at a ratio of 1:8 tumor:effector cells. Tumor GFP^+^ (top) and CAR mCherry^+^ (bottom) areas were measured using Incucyte live cell imaging. Mean±SD (indicated by shaded area) shown. Data are from technical duplicate using CAR T cells from two donors. **(c)** Growth of GFP-labeled Marimo cells (which contain a naturally occurring *CALR* mutation; top) in co-culture with mCherry-labeled T cells (bottom) in the absence or presence of rTGFβ1 (10ng/ml). T cell groups included mCherry negative control (left), mCherry-labeled CAR T cells targeting mCALR (middle), or mCherry-labeled CAR T cells targeting mCALR with dnTGFβRII armor (right). Cells were cultured at a ratio of 1:8 tumor:effector cells. Tumor GFP^+^ (top) and T cell mCherry^+^ (bottom) areas were measured using Incucyte live cell imaging. Data are from technical duplicate using T cells from a single donor. Two-way ANOVA with Dunnett post hoc test. **p-value<0.01; ***p-value<0.001; ****p-value<0.0001. **(d)** Representative flow cytometry plots of live CD3^+^ CD69^+^ cells of the indicated T cell transduced groups in co-culture with Marimo cells at 24 hours. **(e)** % lysis of luciferase-labeled Marimo cells in co-culture with CAR T cells targeting mCALR without (left) or with dnTGFβRII armor (right) in the absence or presence of recombinant TGFβ1 (rTGFβ1; 10 ng/ml) for 48 hours. A range of E:T ratios were tested as indicated on x-axis. mCherry transduced T cells are included as a negative control. Data are from technical duplicate using T cells from a single donor. Mean±SD shown. Two-way ANOVA with Dunnett post hoc test. ****p-value<0.0001 compared with mCherry+vehicle.

